# An organized hippocampal representation of a temporally disjointed experience

**DOI:** 10.64898/2026.12.16.774643

**Authors:** Gilad Tocker, Yuqi Liu, Uju Kim, Jun Young Oh, Feng Xuan, James E. Fitzgerald, Daniel Dombeck

## Abstract

The hippocampus can represent experiences and store episodic memories through the sequential firing of neurons, such as place cells. Such a capability has led to the notion that the hippocampus is fundamentally a sequence-binding machine – effectively binding sequential firing in the hippocampus to sequential experiences. This could represent spaces that preserve the temporal order of experience, yet, based on behavior, animals can extract features from events and cognitively arrange them into “feature spaces” even when nearby elements of these spaces are not experienced nearby in time. If or how the hippocampus represents such feature spaces through neuronal activity and how these representations are learned without experiencing the elements nearby in time is largely unknown. Here we show that the mouse hippocampus can represent a feature space without sequential experience, that this representation is task dependent, and that its structure changes in accordance with changes in the animal’s behavior. These findings match the predictions of action-augmented hidden Markov models that learn cognitive maps from non-sequential experience. We used a non-navigational task where mice must learn a space defined by the height of different visual stimuli, even though neighboring elements in this “height space” were never experienced sequentially within trials. We imaged CA1 neuronal populations in mice engaging in an active discrimination version of this task or in mice passively viewing the same visual stimuli. During active discrimination, more similar heights were represented by more similar hippocampal population representations. This population organization was supported at the single-neuron level by cells with monotonically increasing or decreasing tuning across the height space. In contrast, this structured representation of the height space was absent in the passive viewing task. Overall, our results support a role for the hippocampus in forming relational maps for spaces that extend beyond the temporal order in which the elements were experienced and suggest algorithmic insights into how such maps are formed.

## Introduction

Animals have an ability to remember features about diverse stimuli from different life episodes and then later recall and relate them to each other to inform choices, for example, relating the relative sweetness or sourness of foods consumed on different days. The brain regions and circuits that support the formation of feature-based representations related to this ability are poorly understood. The hippocampus likely plays a key role because it is critical for episodic memory^1–3^ and forms cognitive maps that encode how stimuli relate during experience^4^. However, it remains unclear whether or how the hippocampus represents cognitive maps of general feature spaces.

On the one hand, the hippocampus is best known for forming representations from sequential experiences, such as cognitive maps of physical space during navigation^5,6^, and many hypothesize that the hippocampus learns by binding sequential experiences to sequential neural activity^7–9^. It is therefore possible that the hippocampus is constrained to spaces that preserve the temporal order of experience^9^, such as life episodes^10^ and physical space^8,9,11,12^ (Fig. 1a-c left). The hippocampus can encode such sequential experiences through sequential firing of neurons with partially overlapping firing fields in time, where the similarity between experiences (e.g., spatially nearby locations, temporally close events) corresponds to the degree of neural population overlap (e.g., covariance). A large body of research has demonstrated a range of sequential (adjacent in time) stimuli and events encoded by the hippocampus, including sequences of places^5,6,13^, sound frequencies^14^, odors^15,16^, sounds and odors^17^, cognitive variables^18^, value space^19^, visual stimulus orientation^20^, elapsed time^16,21–31^, and experiences^32^.

**Fig. 1:**
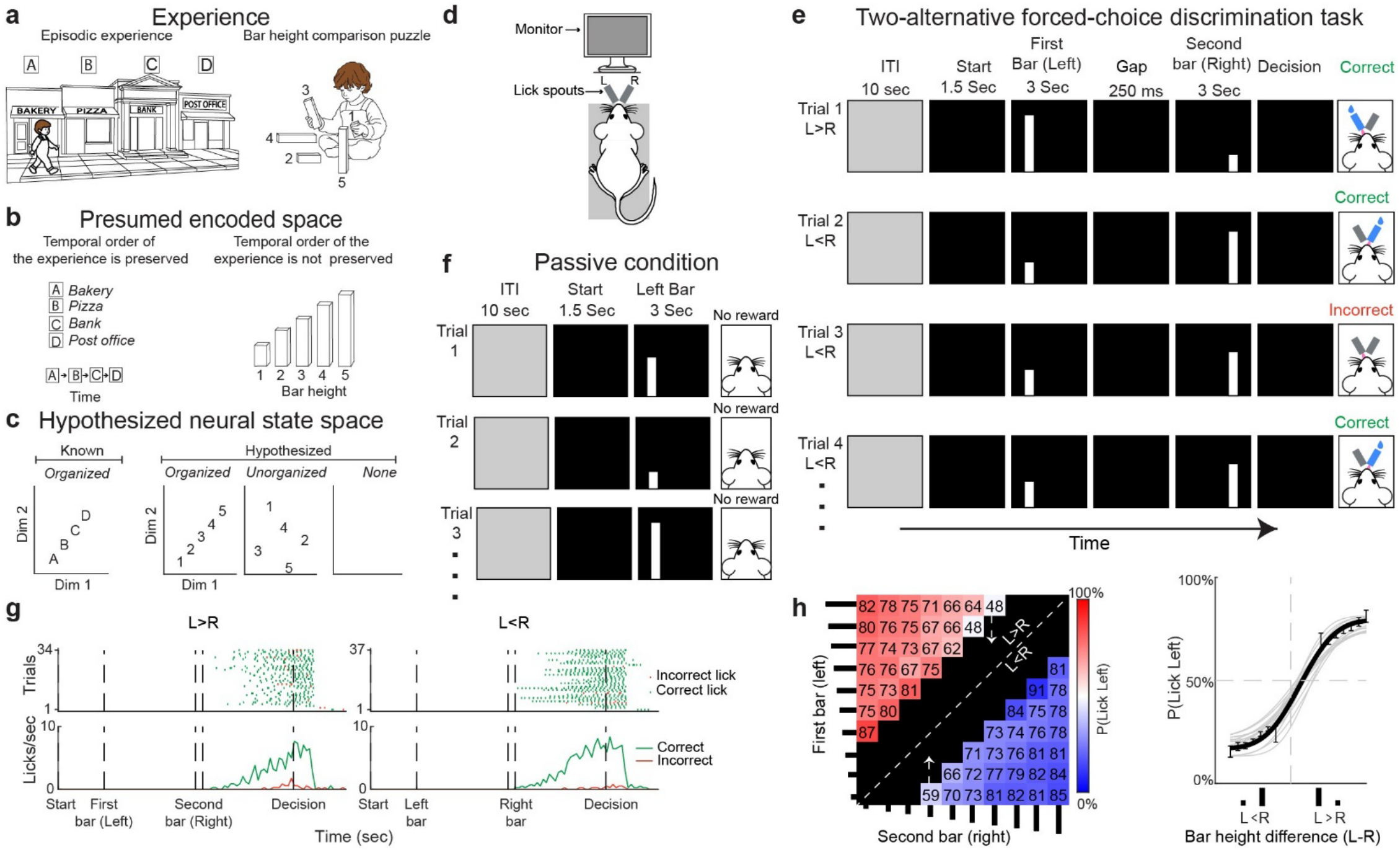
A two-alternative forced-choice discrimination task that decouples stimulus similarity from temporal order. **a**, Two everyday experiences. Left: a child walks past landmarks along a street. Letters mark the temporal order of the experience. Right: a child works to arrange a group of blocks by height by comparing one pair of blocks at a time. **b**, Presumed encoded spaces of the two experiences. Left: an episodic memory in which the temporal order of experience is preserved. Right: a “bar height” feature space (even though bar heights are experienced in random temporal order). **c**, Hypothesized neural state space in CA1. Left: an episodic state space is encoded in CA1 such that events occurring close to each other in time are encoded by more similar neural population representations. Right: height space could be (i) encoded and organized in CA1 such that more similar heights are encoded by more similar neural representations, (ii) encoded but without a clear organization among the neural representations, or (iii) not encoded in the hippocampus (encoded in other brain areas). **d**, Task setup. Head fixed mouse facing a monitor that displays vertical bars. Two waterspouts are positioned in front of the mouse (one left and one right). **e**, Discrimination task trial structure (4 example trials). Inter trial interval (ITI): 10s gray screen. Start cue: 1.5s black screen. Left bar presentation: 3s. Gap: 250 ms black screen. Right bar presentation: 3s. Decision: black screen until lick choice. The mouse is rewarded for licking the spout on the same side as the taller bar. Back to gray screen ITI. **f**, Passive condition trial structure (3 example trials). ITI: 10s gray screen. Start cue: 1.5s black screen. Left bar presentation: 3s. Back to gray screen ITI. The mouse does not receive reward in this condition. **g**, Example licking behavior from a single session. Top raster: x axis, trial time; y axis, trial number. Green dots: licks on correct side; red dots: licks on incorrect side. The first lick after the offset of the second bar counts as the mouse choice. Left panels: left bar taller trials; right panels: right bar taller trials. Bottom: lick rate (licks/sec) computed from the rasters above. **h**, Mouse performance (14 mice, 256 sessions, 44,889 trials). Left heat map: Numbers indicate P(success) for each bar height pair, averaged across all mice and sessions. Y axis, first (left) bar height, x axis, second (right) bar height. Color = P(lick left). Above the diagonal, left bar is taller (correct response left); below the diagonal, right bar is taller (correct response is right). White arrows indicate the observed contraction bias effect. Right: psychometric performance across mice. Thin gray lines: psychometric fits for individual mice (n=14). Black line: average across all mice. Error bars: 95% binomial confidence interval.

On the other hand, many cognitive behaviors require experience to be organized by shared features, regardless of when they occur. Whether the hippocampus can also encode a broader range of spaces^4,33–36^, including organizing stimuli independent of the temporal order in which the stimuli were experienced, is still unknown (Fig. 1a-c right). Intriguingly, recent theories posit such a role for the hippocampus^11,33,37^, and human and animal studies^38–40^ provide indirect support for hippocampal involvement. For example, increased hippocampal activity was observed when human subjects were asked to rearrange sequential word triplets according to the dimension of desirability^41^ or when subjects were asked to infer new relationships between non-sequentially observed pictures based on known relationship pairs^42^. While such studies suggest hippocampal involvement, they do not demonstrate that the hippocampus can explicitly represent feature spaces themselves. For instance, it remains unknown whether hippocampal representations are generally organized as a topological neural feature space— that is, a space in which the degree of overlap between neural population representations corresponds to stimulus feature similarity (e.g. more similar features produce more similar representations)—independent of the order in which the elements of the space were experienced. Discovering such representations would expand the functional scope of the hippocampus, motivate new computational models, and deepen our understanding of how memories are organized.

## Results

To address these questions, we developed a visual comparison task, inspired by previous work in rats^43,44^, monkeys^45,46^, and humans^44,47^, in which mice must determine which of two vertical bars is taller. On each trial a vertical bar appeared on the left side of a screen, followed by a second bar on the right side of the screen (separated by a time gap) (Fig. 1d,e). After the presentation of the second bar, mice received a reward for licking the spout on the same side as the taller bar (“discrimination task”; Fig. 1e; n=14 mice). Crucially, bar heights were selected from this “height space” such that neighboring elements were never presented in the same trial, thus decoupling the height space from the temporal order of experience. In addition, a second group of control mice (n=3) passively viewed the same bars but without rewards or a structured task (“passive condition”, Fig. 1f).

Since such an active discrimination task (Fig. 1e) had not been used in mice previously, we first asked whether mice could learn this task and to what level of success. We developed a stepwise training protocol (see Methods) and found that, on average, mice required ~3 months to reach our performance criteria (success probability of 2/3 in >5 sessions). After reaching these criteria, mice displayed increasing anticipatory licking after the presentation of the second bar, indicating their upcoming choice (Fig. 1g). A total of 256 sessions from 14 different mice met our success criteria, with session success probability ranging from 68% to 88% and performance above chance for nearly all bar height combinations (Fig. 1h, left). Performance showed the expected psychometric pattern with accuracy decreasing as the height difference between the two bars decreased (i.e., as the bars became more similar; Fig. 1h right). Interestingly, we found that success probability decreased in conditions where both bars were large and the first bar was taller than the second, as well as in conditions where both bars were small and the first bar was shorter than the second (Fig. 1h white arrows). This phenomenon, where height estimates of the first stimulus are biased toward the distribution mean is termed “contraction-bias” and has been established in humans^47,48^, monkeys^45^, and rats^43^, but never before in mice. Thus, overall, we established an alternative forced choice discrimination task for mice requiring them to learn a space defined by the heights of different visual stimuli— a feature space—and discovered that contraction bias occurs in mice.

We next asked whether and how the hippocampus represents the heights of the different bars. We used two-photon microscopy to image populations of hippocampal CA1 neurons expressing GCaMP8m in 6 mice performing the discrimination task and in 3 mice in the passive condition (Fig. 2a; n=110,486 total neurons; n=110 sessions; mean±*s. d*. 1004±268 neurons per session). Previous studies in other animals focused either on the second-stimulus epoch to probe stimulus comparison and decision making^49^, or on the gap period to examine working memory^46^. In contrast, we focused our analysis on the epoch when the first bar was on the screen (Fig. 2a right and Fig. 2b left, yellow rectangles), when only a single bar height should be represented. This allowed us to examine how bar height is encoded and organized without interference from comparison or decision-related processes involving the second bar stimulus. For each neuron, we built a first-bar-height tuning curve by averaging first-bar Δ*F*/*F* across trials for each of the ten heights (Fig. 2b right); neurons were classified as bar-height selective based on an information shuffle test (Methods). The tuning properties of single neurons are considered further below, but first we asked whether bar height could be decoded from this population of bar-height-selective neurons. We trained a Bayesian decoder with “leave-one-trial-out” cross-validation to decode bar height during both the discrimination task and the passive condition. We found robust decoding with a mean accuracy of ~45% across the 10 possible heights (chance level=10%) in the discrimination task and, surprisingly, also in the passive condition (Fig. 2c and Extended Data Fig. 1a). Thus, CA1 cell populations carry substantial information about object height, and this information is represented even in the absence of an explicit task.

**Fig. 2:**
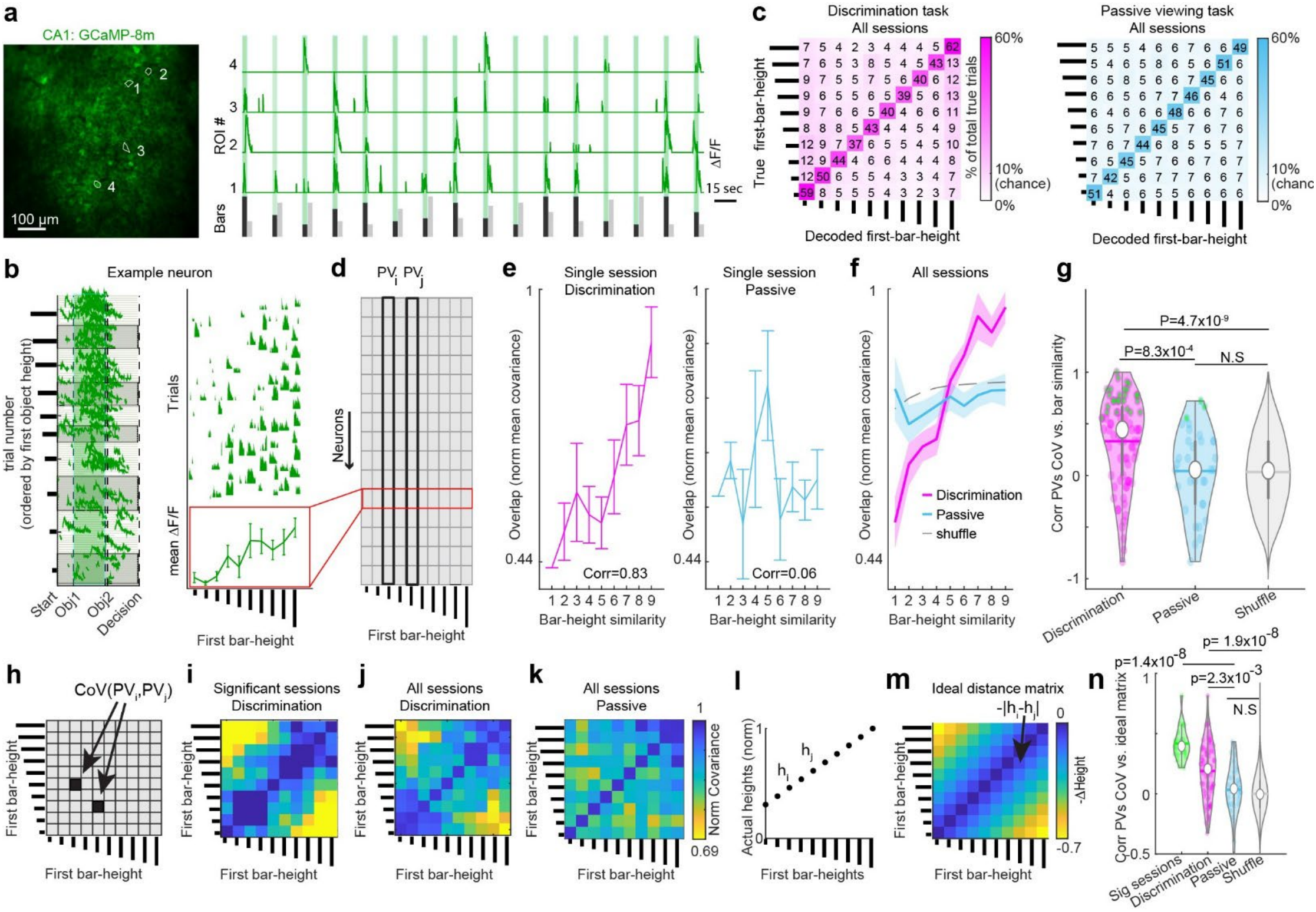
CA1 populations carry substantial information about object height, these population representations are topologically organized across height space, and this topological organization is task dependent. **a**, Left: In vivo field of view showing average fluorescence over a session from an animal performing the discrimination task. Right: Example significant calcium transients (ΔF/F versus time) from four simultaneously imaged cells (top to bottom) during a task session. Yellow windows show the epochs when the first bar was on the screen. **b**, Left: Trial-by-trial activity (n=210 trials) for cell 1 in **a**, sorted by first bar height (largest at top, smallest at bottom). Yellow rectangle marks the epoch when the first bar was on the screen. Right: First-bar-height tuning curve for cell 1 (bottom), constructed from the average ΔF/F over the first bar epoch across trials for each of the ten heights (top). Error bars indicate s.e.m. **c**, Bayesian decoding confusion matrices pooled across all sessions; discrimination task (left, magenta; n=6 mice, n=78 sessions, mean±*s. d*. : 154 ± 32 trials per session) and passive condition (right, blue; n=3 mice, n=32 sessions; mean±*s. d*. : 267 ± 51 trials per session). Decoder accuracy (color scale and numbers at each element) indicates the probability of correctly decoded trials; chance level=10%. **d**, Schematic illustrating construction of population vectors (PVs). Each row corresponds to the mean tuning curve of a single neuron, and each column represents the population activity across neurons for a given bar height (PV). **e**, Example single-session plots of mean PV covariance (population overlap) as a function of bar-height similarity (10 minus height difference)—”overlap similarity curve”—shown for a discrimination task session (left) and passive condition session (right). Error bars indicate s.e.m. **f**, Session-average overlap similarity curves showing mean PV covariance as a function of bar-height similarity (lines, mean; shaded regions±s.e.m.). Magenta, discrimination task (n=6 mice, n=78 sessions); blue passive condition (n=3 mice, n=32 sessions); black dashed line, shuffle control. **g**, Distributions of per-session correlations between mean PV covariance (population overlap) and bar-height similarity. Magenta, discrimination sessions (n=6 mice, n=78 sessions); blue, passive sessions (n=3 mice, n=32 sessions); grey, shuffle. Discrimination versus passive: two-sided Wilcoxon rank-sum, *W* =4886, Z=3.3, p = 8.3 × 10^−4^. Discrimination versus shuffle (see methods) two-sided Wilcoxon signed-rank test, *W* =2662, Z=5.8 p = 4.7 × 10^−9^. Passive vs. shuffle: two-sided Wilcoxon signed-rank test, *W* =318, Z=1.1 p =0.31 (not significant). Green dots indicate individual sessions with significant overlap-similarity correlations (shuffle test, p<0.05; discrimination, n=26 significant sessions (33.3% from 6 mice); passive n = 3 significant sessions from 2 mice). **h**, Schematic illustrating construction of the PV covariance matrix across bar heights. **i-k**, Heat maps of mean PV covariance matrices. **i**, averaged across all significant discrimination sessions (n=6 mice, n=26 sessions); **j**, averaged across all discrimination sessions (n=6 mice, n=78 sessions); **k**, averaged across all passive sessions (n=3 mice, n=32 sessions). **l**, Schematic of how ideal distance matrix was construct. x-axis is the first-bar height and y-axis is the normalized height presented on the screen. Each matrix element represents the negative absolute height difference between pairs of bars. **m**, Ideal distance matrix with color indicating the negative absolute height difference between each pair of bar heights. **n**, Distribution of per-session correlations between actual neural PV covariance matrix and ideal distance matrix. Green, significant discrimination sessions (n=6 mice, n=24 sessions); magenta, all discrimination sessions (n=6 mice, n=78 sessions); blue, all passive sessions (n=3 mice, n=32 sessions); grey, shuffle. Discrimination vs passive: two-sided Wilcoxon rank-sum, *W* = 4.8 × 10^−3^, Z=3, p = 2.3 × 10^−3^. Discrimination versus shuffle (n=6 mice, n=78 sessions): two-sided Wilcoxon signed-rank test, *W* = 2668, Z= 5.6 p =1. 9 × 10^−8^ (see methods). Passive versus shuffle: two-sided Wilcoxon signed-rank test, *W* = 337, Z= 1, p =0.31 (not significant).

Given that the hippocampus represents the heights of the different bars, we next asked how these height representations are topologically organized. For instance, does the overlap between neural populations encoding different bar heights increase with bar-height similarity (that is, are more similar bar heights encoded by more similar representations), an “overlap-similarity” relationship analogous to that observed for physical space? Additionally, given our somewhat surprising finding that bar heights are represented in both the discrimination and passive conditions, we could further address whether any such topological organization of height space was task-dependent.

To quantify population overlap, we computed for each session the covariance between population vectors for every pair of bar heights (Fig. 2d). We then averaged these covariance values as a function of bar-height similarity (defined as 10 minus the absolute difference between bar heights) to obtain an overlap-similarity curve (Fig. 2e). In the discrimination task, many individual sessions showed a systematic increase in neural population overlap as the similarity in bar height increased (Fig. 2e), which we quantified as a correlation value between neural overlap and bar similarity (Fig. 2e). This effect was also robust when averaged across all discrimination sessions (Fig. 2f), and the distribution of correlation values across all discrimination sessions was significantly higher than a random shuffle distribution (Fig. 2g; two-sided Wilcoxon signed-rank test, *W* =2662, Z=5.8, p = 4.7 × 10^−9^). Remarkably, the overlap-similarity organization of height space was task dependent since it was absent in the passive condition (Fig. 2e,f). Correlation values across passive sessions were significantly lower than those in the discrimination task (Fig. 2g; two-sided Wilcoxon signed-rank test, *W* =4886, Z=3.3, p =8.3× 10^−4^) and did not differ from a random shuffle distribution (Fig. 2g; two-sided Wilcoxon signed-rank test, *W* =318, Z=1.1, p =0.31).

We then visualized the structure underlying the organization in the discrimination task by examining the neural covariance matrices (average population vector covariance for each pair of heights; Fig. 2h-k). When we compared these covariance matrices to an ideal distance matrix, constructed by measuring the actual height differences between bar heights (see Methods; Fig. 2l,m), we found that the discrimination task covariance matrices were far more visually similar to, and significantly more correlated with, the ideal distance matrix (Fig. 2i,j,m and n) than the passive condition matrices (Fig. 2n; two-sided Wilcoxon rank-sum test, *W* = 4.8 × 10^−3^, Z=3, p = 2.3 × 10^−3^). This effect could not be explained by coarse categorization alone (Extended Data Fig. 2). Therefore, overall, CA1 populations carry substantial information about object height, and these population representations are topologically organized such that overlap between neural representations of bar height increases with bar-height similarity. Importantly, this topological organization is task dependent and present only during active height discrimination.

We then investigated the tuning properties of single neurons and asked whether particular subgroups might underlie the population organization observed in the height discrimination task (Fig. 2e,f). We applied principal component analysis (PCA) to capture the dominant tuning-curve shapes that best explained the variability across the neural populations. We first focused our analysis on all neurons from the sessions with the strongest overlap-similarity organization of height space (Fig. 3a,b; significant sessions defined in Fig. 2g,n) since we reasoned that the underlying single neuron tuning properties would be most clear in these sessions, but we also confirmed our findings using all neurons from all discrimination sessions (Extended Data Fig. 3). Each of the 10 principal components explained between ~8-13% of the variance. The loading of PC1 and PC2 resembled monotonically decreasing and increasing shapes, respectively, whereas PCs 3-10 exhibited more localized (“peaked”) shapes (Fig. 3c). We grouped neurons based on which PC had their largest projection, yielding ten groups with similar intra-group tuning curve shapes (PC groups) (Fig. 3b). We then tested which PC group(s) might underlie the population overlap-similarity organization observed in the height discrimination task. We used a “leave-one-group-out” analysis where we recomputed the PV covariance matrix ten different times, each time with the neurons of a different PC group excluded. When we correlated each of these matrices to that of the ideal distance matrix (Fig. 2m), we found that only removing PC1 or PC2 groups significantly reduced the correlation (Fig. 3e; compared to distributions built from removing randomly chosen neurons equal in number to the size of each group). In fact, removing both PC1 and PC2 groups reduced the correlation to near zero—a level not significantly different from a random shuffle PV distribution (Fig. 3f). These PC neuron groups can also be used to classify neurons by the tuning curves in the passive condition, and while PC1 and PC2 neuron groups were again identified, they displayed weaker projections compared to the discrimination task, and their correlation to the ideal distance matrix did not exceed that found in a null distribution built by randomizing the height order within each neuron’s tuning curve (Fig. 3g). Thus, only during the discrimination task did PC1 and PC2 neurons exhibit a similarity-overlap organization beyond chance (Fig. 3g). Altogether, these results establish that neurons with near-monotonically increasing or decreasing tuning curves across the height space underlie the population similarity-overlap organization observed in the discrimination task.

**Fig. 3:**
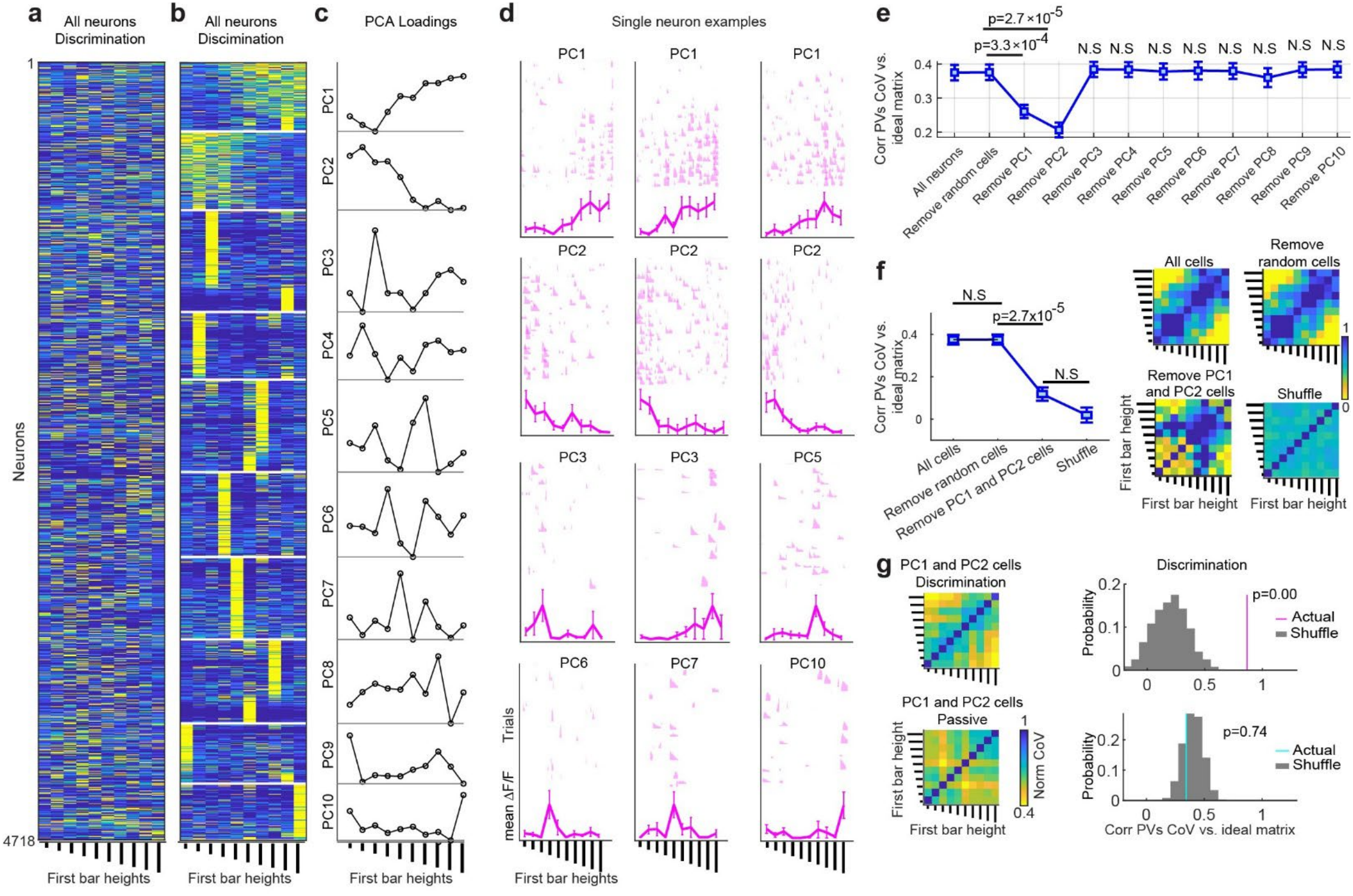
Neurons with ramping tuning curves across the height space underlie the population organization observed in the discrimination task. **a**, Tuning curves for all neurons from the discrimination task (n=6 mice, n=4718 neurons). Each row represents a different neuron’s normalized ΔF/F (color) vs first bar height. **b**, Same neurons as **a**, but reordered such that each neuron is classified by the principal component (PC) on which it has its maximum projection (PC1 and PC2; n=1178 cells, 25% of all cells). **c**, The loadings of the 10 different PCs. **d**, Single neuron example tuning curves (as in **Fig. 2b** right). **e**, Y-axis, mean correlations across all discrimination sessions between real neural PV covariance matrices and ideal distance matrix (from **Fig. 2m**); mean ± s.e.m. X-axis, real neural PV covariance matrices consisted of all neurons, removal of each PC group of neurons one at a time, or removal of an equal number of random (not PC group classified) neurons. Remove random cell versus remove PC1: two-sided Wilcoxon signed-rank test, *W* =256, Z= 3.5, p = 3.3× 10^−4^, Remove random cells versus remove PC2 cells: two-sided Wilcoxon signed-rank test, *W* =276, Z=4.1, p = 2.7× 10^−5^. **f**, Left, same as **e**, but PV covariance matrices consisting of all neurons, removal of both PC1 and PC2 groups, removal of an equal number of random (not PC1+PC2 group classified) neurons, or random shuffled PVs vs height relationship. Right, corresponding covariance matrices for analysis groups at left. All neurons versus remove random cells: two-sided Wilcoxon signed-rank test, *W* = 201, Z= 1.9 p =0.8. N.S. indicates not significant. Remove PC1 and PC2 cells versus remove random cells: two-sided Wilcoxon signed-rank test, *W* = 276, Z= 4.1 p =2.7× 10^−5^. Remove PC1 and PC2 cells verus shuffle: two-sided Wilcoxon signed-rank test, *W* =201, Z= 1.9 p =0.0553. **g**, Left, mean PV covariance matrix computed using only PC1 and PC2 neuron groups for all discrimination task sessions (top) and all passive condition sessions (bottom). Right, mean correlation across actual neural PV covariance matrices and an ideal distance matrix (from **Fig. 2m**) compared to a null shuffle distribution for discrimination sessions (top) and passive sessions (bottom). Null distribution was generated by shuffling the height order within each neuron’s tuning curve, re-projecting the shuffled tuning curves onto the PCs, and reselecting PC1 and PC2 neurons.

Our finding that the neural organization of height space was task dependent raised the question of how task parameters and animal behavior shape this neural organization. To relate the neural organization to the animals’ behavior and to gain algorithmic insight into how such neural organization could be learned, we sought to model the animals’ trial-by-trial behavioral choices. While prior work has modeled decision making and working memory in similar tasks^50–53^, here we sought to model the hippocampal cognitive map of the height space. Recent theoretical work suggests that hippocampal cognitive maps reflect learned representations that allow an animal to predict sensory observations given their actions^33,37,54–57^. We therefore used an action-augmented hidden Markov model (HMM) to model the behavior of mice during our task (Methods). In this model, a hidden state sequence spans the trial and is used to predict observed bar-height sequences and outcomes (reward\no reward) given the animal’s choice (left\right). In navigation tasks, analogous HMM state sequences have been shown to resemble hippocampal spatial codes^33,37,58^. Therefore, here we asked whether an HMM trained only on behavior can account for behavior in our task and provide insights into the hippocampal organization we observed. We represented each trial as a sequence of actions (passively observe, choose left, choose right) and sensory observations (start cue, first bar height, gap cue, second bar height, reward received, end cue) (Fig. 4a-b). Critically, all events, including the different bar heights, were encoded categorically (Fig. 4a-c), meaning the model was not given any built-in notion of similarity or ordering between heights. The model was trained only on mouse behavior and was therefore agnostic to the neural representations and to any assumed geometry of height space.

**Fig. 4:**
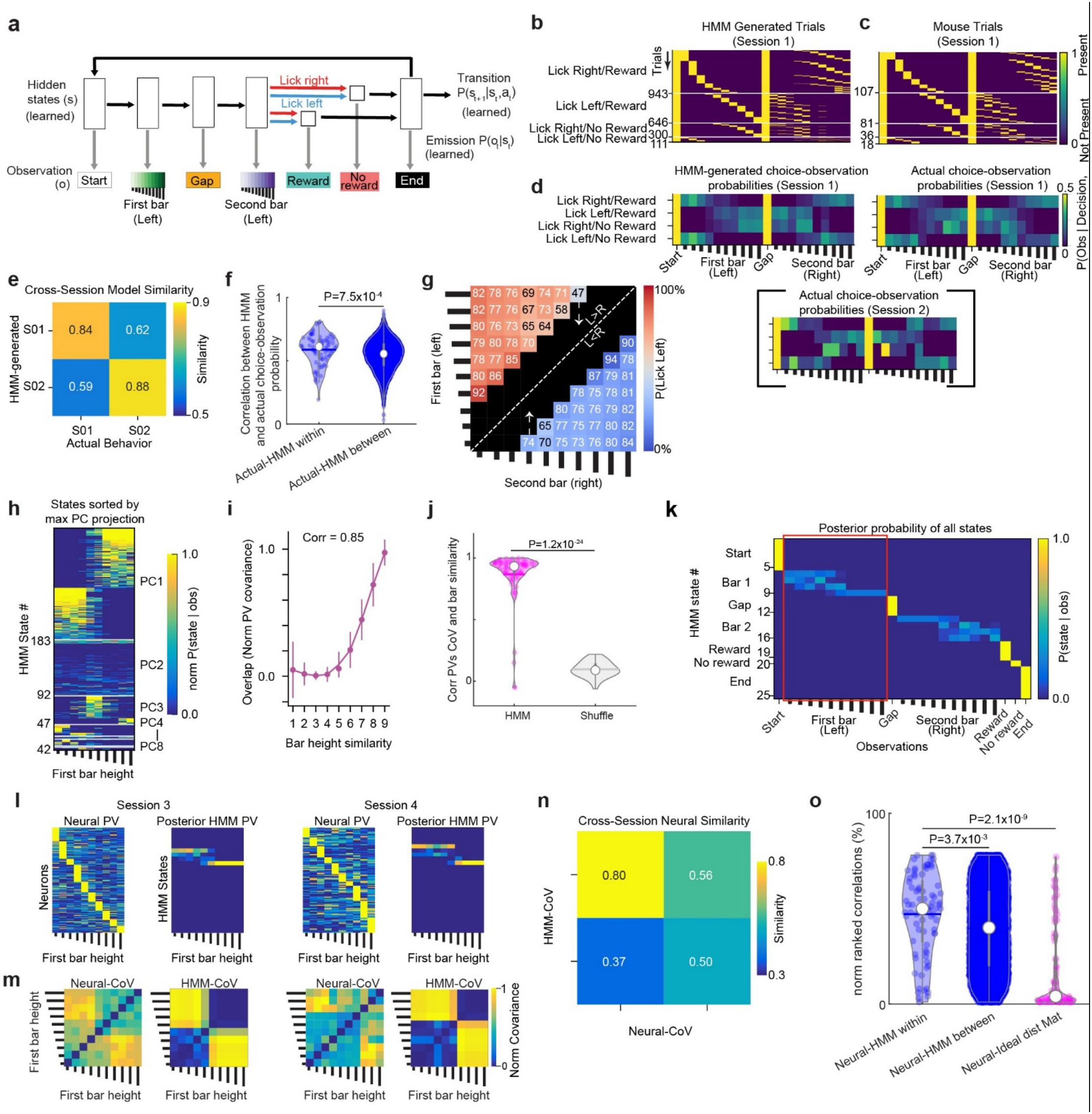
Session-specific hippocampal neural organization is aligned with HMM-derived task space. **a**, Schematic of the action-augmented Hidden Markov model (HMM), comprised of hidden states *s*_*t*_, sensory observations *o*_*t*_, and actions *a*_*t*_ ∈ {*passively observe, lick left, lick right*}. Two sets of probabilities are learned: (1) state-transition probabilities *P*(*s*_*t*+1_|*s*_*t*,_*a*_*t*_), defining the transitions between hidden states conditioned current state and action; and (2) emission probabilities *P*(*o*_*t*_ |*s*_*t*_), defining the probabilities of each sensory observation given current hidden state *s*_*t*_. For each session, we fit a different hidden Markov model that best reproduced the animal’s sensory experiences and choices based on the sequences of bar heights presented each trial. **b**, HMM-generated trials (fitted on one session shown in c). The x-axis indicates sensory observations. Each row corresponds to one synthetic trial, represented as a binary vector with 1 at the index of each observation present in the trial and 0 elsewhere. Trials are ordered along the y-axis by the choice (lick left/ lick right) and outcome (reward\no reward). We generated 2000 trials per session; for visualization, trials were down sampled to match the number of trials in the real session. **c**, Actual animal behavioral trials from the same session shown in b. Conventions are as in b, with trials ordered by choice and outcome. **d**, choice-observation probabilities distribution. The Y-axis indicates choice (lick left/lick right) and outcome (reward\no reward); the x-axis shows sensory observations; color scale indicates observation probability. Left panel: HHM-generated choice-observation probabilities distribution derived from HMM-generated-trials shown in **(b)**. Right: actual animal behavior choice-observation probabilities distribution derived from actual animal behavioral trials set from the same session used to fit the model **(b)**; the lower panel shows actual behavior choice-observation probabilities derived from actual animal behavior trials from a different session. **e**, Correlation matrix comparing HMM-generated and actual animal choice–observation probabilities for the two sessions in panels **c** and **d**. Diagonal entries correspond to within-session correlations, whereas off-diagonal entries correspond to between-session correlations. Color indicates correlation strength. **f**, violin plot of per-session correlations between HMM-generated choice-observation probabilities and actual behavior choice-observation probabilities of a held-out trials (0.4 of total number of trials). Left, within-session HHM and actual data (n= 6 mice, n=78 sessions correlations); right, between-session HMM and actual data (n=6 mice, n=6006 sessions correlations): two-sided Wilcoxon rank-sum, *W* = 3× 10^5^, Z=3.3, p = 7.5× 10^−4^. **g**, Task performance from (synthetic) sessions generated by HMM. We fit an HMM separately for each session (6 mice, 78 sessions) and then generated 2000 synthetic trials from each fitted HMM. For each pair of bar heights, we computed the trial probability that the model reaches the reward state, analogous to P(success) in Fig. **1h**. Each matrix entry shows the probability of reaching the reward state for that bar-height pair, averaged across all trials (6 mice, 78 sessions). The y-axis is the first (left) bar height and the x-axis is the second (right) bar height. Color indicates P(choice = lick left). Above the diagonal, the left bar is taller (correct choice: lick left); below the diagonal, the right bar is taller (correct choice: lick right). White arrows highlight the contraction bias pattern captured by the HMM. **h**, Posterior probabilities of HMM hidden states as a function of first bar height are shown and ordered by the principal component (PC) on which they have the largest projection, grouping states by their dominant height related pattern. **i**, Overlap-similarity curve for the HMM hidden states. Mean covariance (“population overlap”) between population vector of posterior probabilities over states as a function of first bar height difference (bar similarity). Error bars indicate s.e.m. **j**, Distribution of per-session correlations between PV covariance (population overlap) and bar similarity (height difference). Magenta, HMMs for all discrimination sessions (n=6 mice, n=78 sessions); grey, shuffle. **k**, Posterior probabilities of all HHM hidden states for a single session. The x-axis shows the sensory observation, the y-axis lists hidden states, and the color scale indicates posterior probability (0-1). The red rectangle highlights the observations corresponding to the first bar height. **l**, Comparison of neural and HMM population representations from two example sessions. Left: tuning curves of all first-bar-height-selective neurons CA1 neurons. Each row (y-axis) is the tuning curve a single neuron; each column (x-axis) is neural PV for one bar height (i.e. the vector of firing rates across neurons at the height). Right: posterior distribution *P*(*s*_*h*_|*o*_*h*_) of all HMM states from the same session, as a function of first bar height. Each row is one HMM state and each column is HMM PV for one bar height (the vector of state posteriors across states at that height). HMM States with near-zero posterior probability for all first-bar heights show high posterior probability for other observations and are not comparable to the first-bar-height-selective neurons shown at left. **m**, Covariance matrices derived from the population vectors (PVs) in (m). Left: covariance matrix of neural PVs across first bar heights. Right: covariance matrix of HMM PVs across first bar heights. Color scale in each matrix element reflects the covariance (population overlap) between the PVs at two bar heights. **n**, Correlation matrix comparing HMM and neural covariance matrices in **m**. Colors scale show the correlation between the corresponding HMM and neural covariance matrices. Diagonals are the within-session correlations (HMM and neural covariance matrices from same session). Off-diagonal are between-sessions correlations (HMM covariance from one session and neural covariance from another). **o**, Distribution of per-session ranked correlations between neural PV covariance matrices and HMM covariance matrices. Left violin: Neural-HMM within-session ranked correlations, middle violin: Neural-HHM between sessions, right violin: Neural-ideal distance matrix (**Fig. 2m**). Neuro-HMM within sessions (n=6 mice, n=78 sessions correlations) versus Neuro-HMM between sessions (n=6 mice, n=6006 sessions correlations): Two-sided Wilcoxon rank-sum, *W* = 2.7 × 10^5^, Z=2.9, p = 3.7× 10^−3^. Neural-HMM within sessions (n=6 mice, n=78 session correlations) Vs. Neural-ideal distance matrix (n=6 mice, n=78 session correlations): two-sided Wilcoxon signed-rank test, *W* =2620, Z=5.9, p =2.9× 10^−9^.

For each session, we fit an HMM that learned state transition and emission probabilities (Fig. 4a) to best reproduce each animal’s sensory observations and choices based on the bar heights presented in each trial (Fig. 4b-e and Extended Data Fig. 4a; using multiple HMM fits per session, see Methods). We first asked whether the model could capture session-specific animal behavior. To test this, we compared the correlations between the HMM-generated choice-observation probabilities and the animal’s actual behavior probabilities computed from held-out trials (Fig. 4d,e). We found that within-session correlations (n= 6 mice, n=78 session correlations) were significantly higher than between-session correlations (n=6 mice, n=6006 session correlations) (Fig. 4f, g; n=6 mice, n=6006 session correlations: two-sided Wilcoxon rank-sum test, *W* = 3× 10^5^, Z=3.3, p = 7.5× 10^−4^). This indicates that each session’s HMM captured the session-specific statistics of the animal’s behavior. Moreover, the choice-observation probabilities generated by the HMMs reproduced the contraction bias observed in the real behavior (Fig. 1h vs Fig. 4g), confirming that the models captured key features of the animals’ decision statistics.

Having established that the model captures animal behavioral statistics, we next asked whether it can also relate animal behavior to neural organization. Previous work has shown that, in navigation tasks, individual HMM states can resemble spatial activity in hippocampal cells^33,37,58^. We therefore examined how the first bar height was represented in the hidden states of the behaviorally fitted HMM. For each hidden state, we compared its posterior probability as a function of bar height (Fig. 4h,k)—that is, the probability that the state was occupied (“active”) at each height—to neural tuning curves over bar height. Across sessions, we observed a variety of state-tuning profiles, including height-selective peaks and monotonically increasing or decreasing profiles across the height space (Fig. 4h). Importantly, these patterns mirrored the single-neuron tuning curves observed in CA1 (Fig. 3) even though the model was fitted only on mouse behavior and was therefore agnostic to the neural representations. Motivated by this similarity at the single-state level, we asked whether the ensemble of HMM states formed a topologically organized height representation at the population level, analogous to that observed in CA1. Specifically, we tested whether more similar bar heights were associated with more similar patterns of hidden-state posterior probabilities (an overlap-similarity relation). For each session, we constructed “state population vectors” for each bar height, consisting of posterior probabilities of all hidden states given each height (Fig. 4h,k). We then quantified the overlap between these population vectors by computing, for each pair of bar heights, the covariance between their corresponding state population vectors (state population overlap). Plotting the mean covariance as a function of bar-height similarity yielded an “overlap–similarity curve” (Fig. 4i). Across sessions, state population overlap increased systematically with bar-height similarity (Fig. 4i,j), bearing a remarkable resemblance to the overlap–similarity curve observed in neural populations (Fig. 2f,g). Thus, the behaviorally fitted HMM not only captures session-specific behavioral statistics but also exhibits an organized task-space representation of bar height that parallels the hippocampal neural organization. This supports the idea that hippocampal height representations may reflect internal learned predictive representations that help the animal predict sensory outcomes given its actions, even in a non-navigational task where nearby elements of the cognitive map are only experienced non-sequentially.

Mouse performance in the discrimination task varied substantially across sessions (from 68% to 88% correct) and, in addition, the neural structure displayed a wide range of correlations to the ideal distance matrix (Fig. 2n). This raised the possibility that session-to-session differences in each mouse’s behavior might better explain each session’s neural structure than a fixed ideal distance matrix. For example, changes in the animal’s perceived bar heights or in its decision strategy from session to session might be reflected in how CA1 represents the height space. We thus asked whether there was any relationship between the session-to-session variability in the structure of the HMM-derived task space and that of the neural space (Fig. 4l,m). To compare between the two spaces, we computed, for each session, the covariance matrix of the HMM state population vectors across bar heights (using multiple HMMs per session, see Methods) and compared it to the covariance matrix of neural population vectors from the same session (Fig. 4m). When we calculated the correlation between the HMM and neural derived covariance matrices within the same sessions (Neural-HMM within session), we found many sessions in which the two were highly correlated (Fig. 4m,n; see Methods for HMM selection criteria), and overall Neural-HMM within session correlations were significantly larger than Neural-HMM between-session correlations (Fig. 4o; within-sessions n=78, between-sessions n= 6006; two-sided Wilcoxon rank-sum, *W* = 2.7 × 10^5^, Z=2.9, p = 3.7× 10^−3^). Moreover, Neural-HMM within-session correlations were significantly larger than the correlations between the neural covariance matrices and the ideal distance matrix (Fig. 4o; n=78 sessions from n=6 mice; two-sided Wilcoxon signed-rank test, *W* =2620, Z=5.9, p =2.9× 10^−9^). Together, these results demonstrate that session-to-session changes in neural space are well explained by corresponding changes in the structure of the HMM-derived task space. This indicates that hippocampal neural organization flexibly changes across sessions in accordance with changes in animal behavior, rather than reflecting a fixed task geometry.

## Discussion

The rodent hippocampus has traditionally been described as a place mapping system during navigation in which nearby locations in space are encoded by place cells with overlapping firing fields^5,6,13^, leading to a topologically organized neural space with more similar population representations for nearby spatial locations. Recent research has supported a more general interpretation of this idea in which sequential firing in the hippocampus can be bound to arbitrary sequences of experience such as sound frequencies^14^, odors^15,16^, sounds and odors^17^, cognitive variables^18^, value space^19^, visual stimulus orientation^20^, elapsed time^16,21–31^, and experiences^32^. Our research here is different from this prior research because we developed a task that explicitly decouples the elements (features) of the space from the temporal order in which they were experienced. We then discovered a topologically organized representation of this space that was feature based rather than temporal order based. This extends the scope of spaces the rodent hippocampus is known to represent and supports the theoretical idea that the hippocampus can serve as a general relational processing system^4,33,36^.

Together, our findings converge with, and add to, prior evidence that the hippocampus supports relational reasoning. For example, a human fMRI study found a relational, grid-like map when knowledge was embedded in a continuously varying “bird space” that was experienced sequentially in time, and a parallel study in rats demonstrated hippocampal representations of continuously changing sound frequency^14^. Other work has shown similarity structures for discrete binary feature spaces, such as reward versus no reward or big versus small categories. For instance, another human fMRI study found a hierarchy between concepts based on body features with two discrete values (big-small)^59^, and foundational work in rats showed that during a task allowing dissociation of multiple binary dimensions (two positions, reward\no reward, two contexts), population activity patterns were more similar for the same category within each dimension^60^. A third line of research has shown hippocampal involvement in behavioral inference, including classic lesion studies demonstrating impaired transitive inference in rats after ablations of hippocampal connections with the neocortex^38,39,61^, as well as more recent studies in mice and in humans^56^. Our study extends this literature by demonstrating that the hippocampus can encode relational spaces that are not experienced sequentially, thereby revealing a previously uncharacterized domain of hippocampal representation. Moreover, by using 10 different heights, we reveal a graded topological organization across multiple feature values rather than binary categories (see Methods and Extended Data Fig. 2). This neural representational structure provides a potential neural substrate for behavioral inference and establishes a framework for comparing the shared and distinct neural mechanisms by which the hippocampus represents sequential-experience-based spaces and non-sequential spaces.

While our finding that non-sequentially visited spaces can be mapped by organized neural representations in the hippocampus appears contradictory to the traditional sequence-binding view of the hippocampus^7–9^, more general sequence generator models^33,37^ and our action-augmented HMM may reconcile these apparently different functions of the hippocampus. We demonstrated that this model can account for some of the behavioral variability displayed by mice in individual sessions, and that state transition and emission probabilities in the model (learned from individual session behavior) aligned with hippocampal neural encoding at both the single cell and population levels. Thus, the action-augmented HMM model provides an intuition for how the hippocampus could bind feature information across trials— though in single trials neighboring locations in the height space were never experienced together, the model uses the information from each trial to update probabilities of state transitions and emissions to perform prospective coding. Over the many trials of a session, these probabilities are updated across non-sequential experience, and thus the organization of the height space is stored as probabilities. Importantly, the hippocampus-like topological organization only appeared when the model’s transition and emission matrices were both learned and the model was limited to have a small number of states, suggesting resource-limited hippocampal encoding. Remarkably, closely related HMM models were also recently applied to model hippocampal encoding and learning in spatial navigation tasks (all sequentially visited spaces)^37,58^. Thus, based on this previous work and the research presented here, HMM model variants appear to provide an understanding of how the same computation (hidden state inference) can lead to learning the relevant structure of both sequentially and non-sequentially visited spaces.

HMMs are not, however, neural network models, and they therefore provide limited insights into the biological neural mechanisms for how these neural computations are learned or how information from different trials might be combined into one integrated representation. Several neural mechanisms have been proposed for binding of stimuli that were not experienced adjacent in time, most notably sharp-wave ripple associated replay^62–64^, which is thought to reactivate previous experiences to allow for binding across longer periods. Future research will be needed to explore if such a mechanism or other mechanisms do indeed bind non-sequential experiences in a task such as ours.

Interestingly, mice that passively viewed the stimuli still exhibited CA1 activity capable of discriminating individual bar heights, but these height representations were not organized into a topological neural space. This indicates that object-height information reaches CA1 from visual areas, even without an explicit task, and that the topological organization observed during discrimination is unlikely to reflect improved visual acuity. Instead, it suggests a task-dependent, higher-order process that reorganizes features representations according to behavioral demands. This interpretation is consistent with previous spatial navigation research showing that hippocampal coding is significantly affected by task engagement^65^. More broadly, our results suggest that the mechanisms underlying the ability of the hippocampus to bind and organize information across experiences are selectively upregulated during active task performance. Acetylcholine signaling has been associated with changing neural states based on attentional demands and has recently been tied to altered place coding during task disengagement^66^. Such neuromodulator systems, and their effects on circuit states, represent an interesting path forward for understanding the mechanisms of non-sequential feature space encoding in the hippocampus.

## Methods

### Mice in the study

All mouse procedures were approved by the Northwestern University Institutional Animal Care and Use Committee. A total of 17 male C57BL/6 mice between ages of 10 weeks to 18 months were used in the study. 14 mice met the behavioral inclusion criteria (success probability of 2/3 in >5 sessions) and were included in behavioral analyses of the “active” discrimination task. Of these, 6 mice underwent hippocampal CA1 imaging during the discrimination task. A separate group of 3 mice was used for hippocampal CA1 imaging during the passive-viewing condition.

### Behavioral experiment setup

All behavioral tasks were programmed, and data were collected using MATLAB and Psychtoolbox-3 (version 3.0.62)^67^. Head-fixed mice were positioned on a 7.5 cm diameter treadmill (to reduce stress; not part of the task). Visual stimuli were displayed on a 24-inch LG monitor placed 23.5 cm directly in front of, and centered on, the mouse. Stimuli consisted of vertical bars with a fixed width of 4.5 cm and one of 10 possible heights ranging from 5.5 cm to 19 cm in 1.5 cm increments. Two water spouts were positioned in front of the mouse for response reporting and reward delivery (Fig. 1d).

### Training procedure

The training protocol consisted of six stages that progressively shaped stimulus–response associations and then introduced the sequential bar-height discrimination task.

#### Stage 1 (spout training; no visual stimuli)

No visual stimuli were displayed on the monitor. On each trial, one of the two water spouts was designated as correct (randomly alternating across trials), and mice were rewarded for licking the correct spout.

#### Stage 2 (single-bar side association; self-terminated stimulus)

Each trial began with a 10 s gray inter-trial interval (ITI), followed by a 1.5 s dark-screen start cue. A single large bar then appeared on either the left or right side (randomly across trials) and remained on-screen until the mouse licked. Mice were rewarded for licking the spout on the same side as the bar. Criterion performance: 75–80% correct.

#### Stage 3 (single-bar side association; fixed duration stimulus)

Trial timing was the same as Stage 2 (10 s gray ITI → 3 s dark start cue), but the single large bar was presented on the left or right for a fixed duration of 3 s, followed by a dark screen. Mice were rewarded for licking the spout on the same side as the bar. Criterion performance: 75–80% correct.

#### Stage 4 (simultaneous two-bar discrimination; easy extreme pair)

After the 10 s gray ITI and 1.5 s dark start cue, two bars were presented simultaneously for 3 s: the largest bar on one side and the smallest bar on the other side (side assignment randomized). Mice were rewarded for licking the spout on the side of the largest bar. Criterion performance: 75–80% correct.

#### Stage 5 (sequential discrimination; extreme pair)

Mice were trained on a sequential version using only the two extreme heights (largest vs. smallest). Each trial consisted of: 10 s gray ITI → 1.5 s dark start cue → 3 s presentation of the first bar (largest or smallest) → 250 ms dark gap → 3 s presentation of the other bar. Mice were rewarded for licking the spout corresponding to the larger of the two bars. Criterion performance: 75–80% correct.

#### Stage 6 (final task; sequential discrimination with varied heights)

The final stage used the same sequential timing as Stage 5 (10 s gray ITI → 1.5 s dark cue → 3 s first bar → 250 ms gap → 3 s second bar) but included multiple bar heights rather than only extreme pair. On each trial, the two bars differed in height by at least 6 cm. Mice were rewarded for licking the spout corresponding to the larger bar. Criterion performance: 75–80% correct.

### Passive condition

For passive condition group of mice (n=3). Mice were head fixed on the rig and were presented with 10 s gray ITI → 1.5 s dark cue → 3 s first bar (Left). Each session took 1-1:30 hours. We first allowed the animal to become accustomed to the rig for 10 days. After 10 days we started imaging CA1 and collected data. The mice passively viewed the bars without having to do any behavior during the task

### Surgery and retraining

After mice reached criterion on the final stage, GCaMP8m was injected in CA1 and an imaging window was implanted (see surgery). Following recovery, mice required ~1 month to return to criterion performance on the final task.

If animals perform well stage 6 after imaging, we decreased the minimum height difference to 4.5 cm (n=3 mice).

### Psychometric curve

Psychometric curves (Fig. 1h) were constructed by pooling trials across all sessions and computing, for each bar-height difference *x*, the fraction of trials in which the mouse chose the right spout. These choice fractions were then fit with a cumulative Gaussian psychometric function^68,69^:

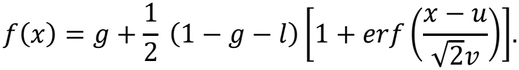

Here, *x* is the height difference between the two bars, *f*(*x*) is the predicted probability of choosing right, *g* is the guess rate (lower asymptote), *l* is the lapse rate (so the upper asymptote is 1 − *l*), *u* is the midpoint (threshold) of the transition, and *v* controls the spread (inversely related to slope). We fit this function separately for each mouse (*n* = 14) and then combined behavioral data across mice for the summary curve (Fig. 1h).

### Surgery

Surgeries were performed after mice reached ≥70–80% task performance on the final training stage for at least two consecutive sessions. Male C57BL/6 mice (~6 months old) were anesthetized with 1–2% isoflurane. GCaMP8m was expressed in hippocampal CA1 by injecting 90–125 nl of AAV1.syn.GCaMP8m. WPRE.SV40 (2.5 × 10^13^ genome copies ml) via a beveled glass micropipette. A 1-mm craniotomy was made over the right hippocampus (1.8 mm lateral, 2.3 mm caudal to bregma), and the pipette was lowered 1.3 mm below the dura. After injection, the pipette was held in place for 15 min and then slowly withdrawn. A hippocampal imaging window (stainless-steel cannula with glass coverslip) was implanted, and a titanium head plate and light-blocking ring were cemented to the skull as described previously^70,71^. Mice were subsequently water-restricted (0.8–1 ml a day) for the duration of the study.

### Two-photon imaging

Hippocampal CA1 imaging was performed through the implanted hippocampal window using a custom movable-objective two-photon microscope (Sutter Instruments) equipped with a 20×/0.45 NA air objective (LUCPLFLN40x, Olympus) and controlled by ScanImage 5.1, as described previously^70,71^. Time-series movies were acquired using bidirectional scanning at 30 Hz over a 700 × 700 µm field of view (512 × 512 pixels) during ~120-min behavioral sessions.

### ROI detection and fluorescence trace extraction

Image registration, ROI detection, and raw fluorescence trace extraction were performed using Suite2p^72^. Fluorescence traces were converted to ΔF/F using the 8th-percentile baseline method^73^ with a 60-s sliding window (1,800 frames). Significant calcium transients were identified using the ratio of positive to negative going events, as described previously^73^.

### First height Tuning curves

Analyses focused on the epoch during which the first bar was presented (Fig. 2b, left yellow rectangle), when only a single bar height was available and no comparison with the second bar could occur. This allowed assessment of bar-height encoding independent of decision or comparison related processes. For each neuron, a first-bar height tuning curve was constructed by summing ΔF/F of significant calcium transients during the first-bar presentation and averaging across trials with the same bar height (ten heights total; Fig. 2b, right; Fig. 3d). First-bar height information^74^ was then computed for each neuron and expressed in bits per action potential,

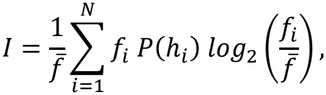

where 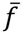 is the mean fluorescence change across all heights, *N* is the number of height bins (10), *f*_*i*_ is the mean fluorescence change in the *i*th height bin, and *P*(*h*_*i*_) is the probability of presenting height *i* in the session. To identify neurons carrying information about first bar-height, a null distribution of information values was generated for each neuron by randomly permuting first-bar heights across trials within a session. This procedure preserved the structure of the neural activity while dissociating it from bar height. Tuning curves and information values were recomputed for 1,000 permutations. Previous studies have shown that population-level variables (e.g., spatial position) can be reliably decoded even when individual neurons exhibit relatively weak tuning, provided their information exceeds a modest shuffle threshold^74^. Accordingly, to exclude only neurons with no relationship to first-bar height while retaining neurons that may contribute to population-level encoding, we included all neurons whose first-bar height information exceeded the twentieth percentile of their shuffled distribution in subsequent analyses.

### Decoding first bar height

Bayesian decoding was used to estimate the first-bar height based on population calcium activity. Decoding was performed on the likelihood of observing significant calcium transients within 3-s time bin (Δ*t* = 3 s) during the first-bar presentation. Assuming conditionally independent neuronal responses^74^, the posterior probability of height *h*_*i*_ given the observed activity vector *n* = {*n*_1_, …, *n*_*M*_} computed as

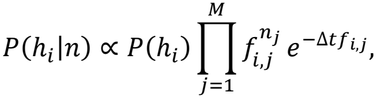

where *P*(*h*_*i*_) is the prior probability of presenting height *i, f*_*i,j*_ is the mean ΔF/F response of neuron *j* to height *i, n*_*j*_ is the observed ΔF/F of significant calcium transients for neuron *j* within the 3-s window, and *M* is the total number of neurons included in the decoder (all neurons passing the shuffle information criterion). The decoder was trained using a leave-one-trial-out cross-validation procedure: tuning curves were computed from all trials except one, and decoding was performed on the held-out trial using the same neuronal population. The decoded height was defined as the height with the maximum posterior probability. Decoding performance was summarized using confusion matrices (Fig. 2c), constructed by counting all trials of all sessions for which height *i* was presented and height *j* was decoded. Each row of the matrix was normalized by the total number of trials with true height *i*, yielding the conditional probability of decoding height *j* given true height.

### Overlap-similarity curve

Population vectors (PVs) were constructed by concatenating the tuning-curve values of all neurons for a given bar height (Fig. 2d). Specifically, the PV for height bin *i* was defined as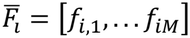, where *f*_*i,j*_ is the mean response of neuron *j* at height *i*, and *M*is the total number of neurons. The overlap between PVs corresponding to heights *i* and height *k* was quantified using their covariance, defined as

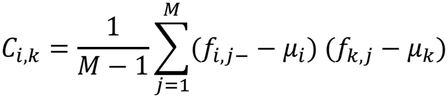

Where *µ*_*i*_ is the mean of 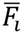 and *µ*_*k*_ is the mean of 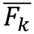. To assess how population overlap depended on height similarity (height difference), covariances were grouped by height difference ∣ *k* − *i* ∣ and averaged across all PV pairs with the same height difference, yielding a covariance curve as a function of height difference (overlap-similarity curve). Each overlap-similarity curve was normalized by its sum (Fig. 2e). Condition-level overlap-similarity curves (Fig. 2f) were obtained by averaging normalized covariance curves across all sessions within a given condition (discrimination or passive). To quantify the relationship between population-overlap and height similarity, we computed the correlation between the average covariance and height difference for each session (Fig. 2g). Statistical significance was assessed using a shuffle-based null distribution. For each session, PVs were randomly permuted across height bins, preserving the structure and covariance of the PVs while dissociating them from bar height and height differences. Covariance curves and correlations were recomputed for 1,000 permutations. A session was considered to exhibit a significant relationship between population covariance and height difference if its correlation exceeded the 95th percentile of the shuffled distribution (Fig. 2g green dots). To test whether the observed organization could be explained by coarse categorization (small vs. large heights), we performed a second shuffle in which PVs were permuted only within each category (smallest five heights and largest five heights), followed by recomputation of overlap-similarity curve and the correlation between the average covariance and height difference (Extended Fig. 2). Under this categorization null, if covariance organization reflects only “small vs. large” grouping, then permuting PVs within categories should not systematically reduce the correlation between the average covariance and height difference.

### Neural covariance matrix

Covariance structure was quantified separately for each recording session. For each session, we first restricted analysis to bar heights with sufficient sampling (>=7 trials). We then computed a population vector (PV) for each included height and calculated the covariance between PVs for every pair of heights *i* and *k*, yielding a height-by-height PV covariance matrix *C* (Fig. 2h). To control for overall scale differences across sessions, each session’s covariance matrix was normalized by its total sum (so that ∑_*i,j*_ *C*_*i,j*_ = 1). Condition-level covariance matrices were obtained by averaging normalized matrices across sessions within each group (significant sessions, all discrimination sessions, or all passive sessions; Fig. 2i–k). To assess whether covariance structure reflected height similarity, an ideal distance matrix was constructed based on the absolute physical height differences between all bar-height pairs (Fig. 2l, m). This matrix was normalized by its maximum value and sign-inverted so that positive correlations corresponded to greater similarity between covariance structure and height proximity (Fig. 2n). For each session, the Pearson correlation between the covariance matrix and the ideal distance matrix was computed (Fig. 2n). Statistical significance was assessed using a shuffle-based null distribution: PVs were randomly permuted across height bins, and covariance matrices and correlations with the ideal distance matrix were recomputed for 1,000 permutations, preserving the structure and covariance of the PVs while dissociating them from bar height and height difference (Fig. 2n). To test whether the observed organization could be explained by coarse categorization (small vs. large heights), we performed a second shuffle in which PVs were permuted only within each category (smallest five heights and largest five heights), followed by recomputation of covariance matrices and the correlation with ideal distance matrix (Extended Fig. 2). Under this categorization null, if covariance organization reflects only “small vs. large” grouping, then permuting PVs within categories should not systematically reduce the correlation to the ideal similarity matrix.

### Classification of neurons into principal component (PC) groups

To classify neurons based on their tuning-curve structure, we applied principal component analysis (PCA)^67^ to the first-bar height tuning curves of all neurons that passed the information criterion (discrimination task and passive task). PCA was used to identify dominant tuning-curve shapes that captured variability across the neuronal population (Fig. 3a-c). Each of the 10 principal components (one per height) explained between ~8-13% of the variance. Neurons were grouped according to the principal component on which they showed the largest projection, resulting in ten principal component (PC) groups with similar tuning-curve shapes within each group (Fig. 3b,d).

### Contribution of PC groups to overlap-similarity organization

To quantify the contribution of each PC group to the overlap-similarity organization of population activity, we performed a leave-one-group-out analysis. For each session, the population-vector (PV) covariance matrix was recomputed ten times, each time excluding neurons belonging to one PC group (PC-group–excluded covariance matrix). Each PC-group–excluded covariance matrix was then correlated with the ideal distance matrix (Fig. 2m,n), yielding a distribution of correlation values across sessions for each excluded PC group (Fig. 3e). As a control, for each session, we randomly removed the same number of neurons as in each PC group and recomputed random-cell–excluded covariance matrices, which were also correlated with the ideal distance matrix. This random removal procedure was repeated 100 times per session to generate a null distribution of correlations (Fig. 3e,f). A PC group was considered to significantly contribute to similarity–overlap organization if the distribution of correlations obtained by excluding that PC group differed significantly from the distribution obtained by excluding random neurons (two-sided Wilcoxon rank-sum test; Fig. 3 e,f). For analyses involving combinations of two PC groups (Fig. 3 f), the same procedure was repeated while excluding two PC groups simultaneously, with an equivalent number of randomly selected neurons removed for comparison.

### Quantifying overlap-similarity organization within PC1 and PC2 groups

To quantify overlap-similarity organization within the PC1 and PC2 neuron groups, we first computed population-vector covariance matrices using only neurons assigned to the PC1 and PC2 groups, separately for the passive and discrimination conditions (Fig. 3g). Because both PC1 and PC2 groups were preclassified based on ramping-like tuning properties, covariance structure was present in both conditions. To assess whether this organization exceeded chance levels, we generated a shuffle-based null distribution for each condition. For each neuron, the order of heights in its tuning curve was randomly permuted, preserving the overall response magnitude while randomizing tuning-curve shape. The shuffled tuning curves were then projected onto the original principal components and reclassified into PC groups using the same criteria as for the real data. Using the shuffled population, we recomputed the PC1–PC2 covariance matrix and calculated its Pearson correlation with the ideal distance matrix (Fig. 2m,n). This procedure was repeated 1,000 times to generate a null distribution of overlap-similarity organization for the PC1 and PC2 groups (Fig. 3g), against which the observed correlations were compared.

### Action-augmented hidden Markov Models

Action-augmented hidden Markov models (aHMMs) are an extension of the traditional HMMs in which actions happen at every time step (conditional on the current hidden state) and the hidden state at the next time step depends on both the current hidden state and the current action (Fig. 4a). The joint probability distribution of observations and actions is thus,

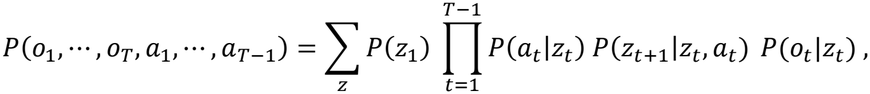

where *o*_1_, …, *o*_*T*_ represent the observation sequence, *a*_1_, …, *a*_*T*−1_ represent the action sequence, and *z*_*t*_ represents the hidden state at time *t*. Learning an action-augmented HMM requires optimizing the vector of prior probabilities *π*: *π* = *P*(*z*_1_), the action-dependent transition matrices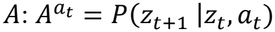, the emission matrix *B*: *B* = *P*(*o*_*t*_ |*z*_*t*_), and the policy matrix *µ*: *µ* = *P*(*a*_*t*_ |*z*_*t*_). Note that unlike Clone Structured Cognitive Graphs (CSCGs)^37^, our action-augmented HMMs do not perform state cloning but instead learn the full emission probabilities alongside action-dependent transitions (Fig. 4a). The standard algorithm to train HMMs is the EM algorithm, which in this context is known as the Baum-Welch algorithm. Action-augmented HMM equations require a few simple modifications with respect to the HMM equations^75^.

### E-step

Forward pass: calculating the probability of reaching state *i* at time *t*+ 1 by marginalizing over all previous states under action-dependent transitions:

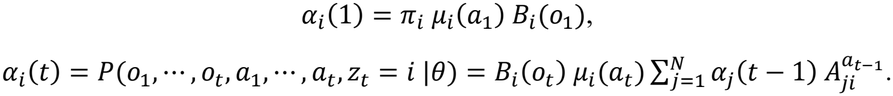

#### Backward pass

calculating the probability of generating all future actions and observations given state *i* at time *t*:

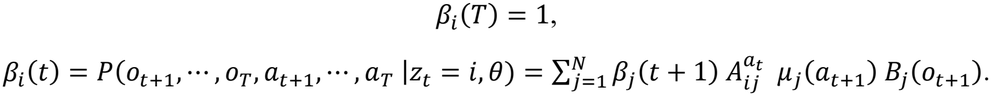

### M-step

Update prior probability as the expected probability that the sequence starts in state *i*:

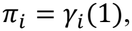

where

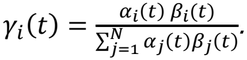

Update transition probability as the expected fraction of transitions out of state *i* that go to state *j*:

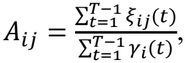

where *γ*_*i*_ is defined as above and

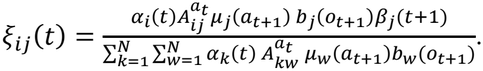

Update policy probability as the probability of emitting action *a* while in state *i*:

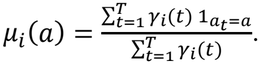

Update the emission probability as the probability of emitting observation *o* while in state *i*:

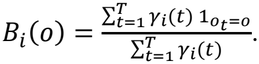

### Modelling

We trained the model on sequences of discrete actions and sensory symbols mimicking the sequence of actions made and stimuli experienced by individual mice in individual sessions. The three possible actions were left choice, right choice, and passive stimulus observation, and these actions were each represented by a single action symbol. A single sensory symbol similarly represented the start-of-trial cue, each one of the heights of the left bar, the gap cue, each one of the heights of the right bar, the reward, the absence of reward, and the end-of-trial cue. A single trial was structured as *start, left bar, gap, right bar, reward time*, and *end*, and the actions performed in the trial were structured as *observe, observe, observe, left* or *right, observe*, and *observe* (one row in Fig. 4b) For each session of the experiment, we fit 101 models with different random initializations to increase coverage of the solution space. The trial-observations and actions were constructed from behavioral data of the session.

We built the models with 25 hidden states, and the state priors, policies, emission matrices, and transition matrices were initialized independently from uniform distributions and normalized to form valid probability distributions. After the training loss converged, we performed validation on a held out test set by calculating the percent deviance explained (*PDE*), where

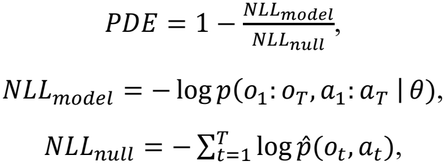

and

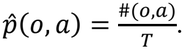

### Inference

Once the model parameters were learned (Extended data fig. 4a), we performed inference on each trial to obtain the posterior distribution over hidden states at every time step. In our analyses, we only required the model’s belief state at the time step when the first bar (left) was presented, which was calculated as an online posterior 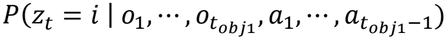. For each trial, we calculated the online posterior at every time step up to the obj1 presentation time. These belief vectors capture the model’s internal representation based only on information available up to that point in the trial, mirroring the animal’s online state when seeing the first bar (left). We then stacked the posteriors across trials to build the model representation matrices used in all model-neural representational comparisons.

### Analysis of first bar (left) single hidden states (Fig. 4h)

Using best-PDE models selected for each session, we quantified hidden-state tuning to left-bar height and summarized the resulting population structure with PCA. To characterize how individual hidden states were tuned to stimulus features, we used the same posterior state distributions described above. For each occurrence of a left bar height observation, we accumulated posterior state probabilities across trials. Averaging these posteriors over all occurrences of each height yielded a state–height tuning matrix. We performed PCA on this tuning matrix, selecting the smallest number of components explaining at least 95% of the variance. Each state was assigned to a PC “group” according to the component on which it had the largest absolute projection. Within each PC group, states were ordered by the signed magnitude of their projection.

### Quantifying overlap-similarity curve (Fig. 4i and j)

Using the posterior vectors (PV) defined above, we examined how similarity between stimulus conditions related to similarity in the model’s internal representations. For each session’s best-PDE model, we compared PV covariance across pairs of bar-height conditions, grouping left-bar height pairs by their relative height difference. We summarized this relationship by computing the correlation between bar-height similarity and PV covariance (Fig. 4j).

We used each trained model as a generative process to sample synthetic trials and assess whether the learned parameters capture the behavioral statistics of the animal. Generation begins by sampling an initial hidden state

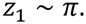

At each time step *t*, the model:

1. Samples an action from the policy of the current state:

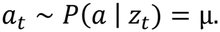
2. Samples an observation from the emission matrix of the current state:

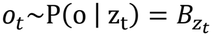
3. Transitions to the next hidden state using the action-conditioned transition matrix:

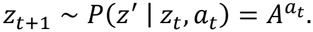

We generated 2000 synthetic trials per session (Fig. 4b), filtered out trials with min height difference less than the session behavioral data, and computed the resulting action distributions and observation probabilities (Fig. 4d). These generated statistics were compared against the behavioral session data (Fig. 4c, e, f) to evaluate whether the model learned a stable and behaviorally meaningful internal representation.

### Quantification of choice policy (Fig. 4g)

Using synthetic trials generated from each session’s trained model, we quantified the model’s choice policy as a function of the left and right bar heights. For each valid height pair (*h*_*L*_, *h*_*R*_), we pooled sampled trials across sessions and computed the fraction of trials in which the model selected the left option, yielding an estimate of *P*(lick left ∣ *h*_*L*_, *h*_*R*_). Reward probabilities *P*(reward ∣ *h*_*L*_, *h*_*R*_)were computed analogously based on the sampled outcomes.

### Cross-session matching behavioral models to neural covariance structure (Fig. 4o)

For each session, we fit 101 models with different random initializations to increase coverage of the solution space. From these, we selected the 10 best-performing models, defined as those with the highest percentage of deviance explained (i.e., best fits to the behavioral data). For each selected model, we computed a covariance matrix from the population vector (PV) of the posterior state probabilities.

To compare model and neural representations across sessions, we performed a cross-session matching procedure. For a given pair of sessions (A and B), we compared the neural covariance matrix from each session to the set of 10 model-derived covariance matrices from the *other* session. Specifically, for neural covariance from session A, we identified the single model (among the 10 models fit to session B) whose covariance matrix showed the highest correlation with session A’s neural covariance. Likewise, for neural covariance from session B, we independently selected the best-matching model from the 10 models fit to session A. Importantly, the model selected to best match session A’s neural covariance was not constrained to be the same model selected to match session B’s neural covariance.

**Extended Data Fig. 1.**
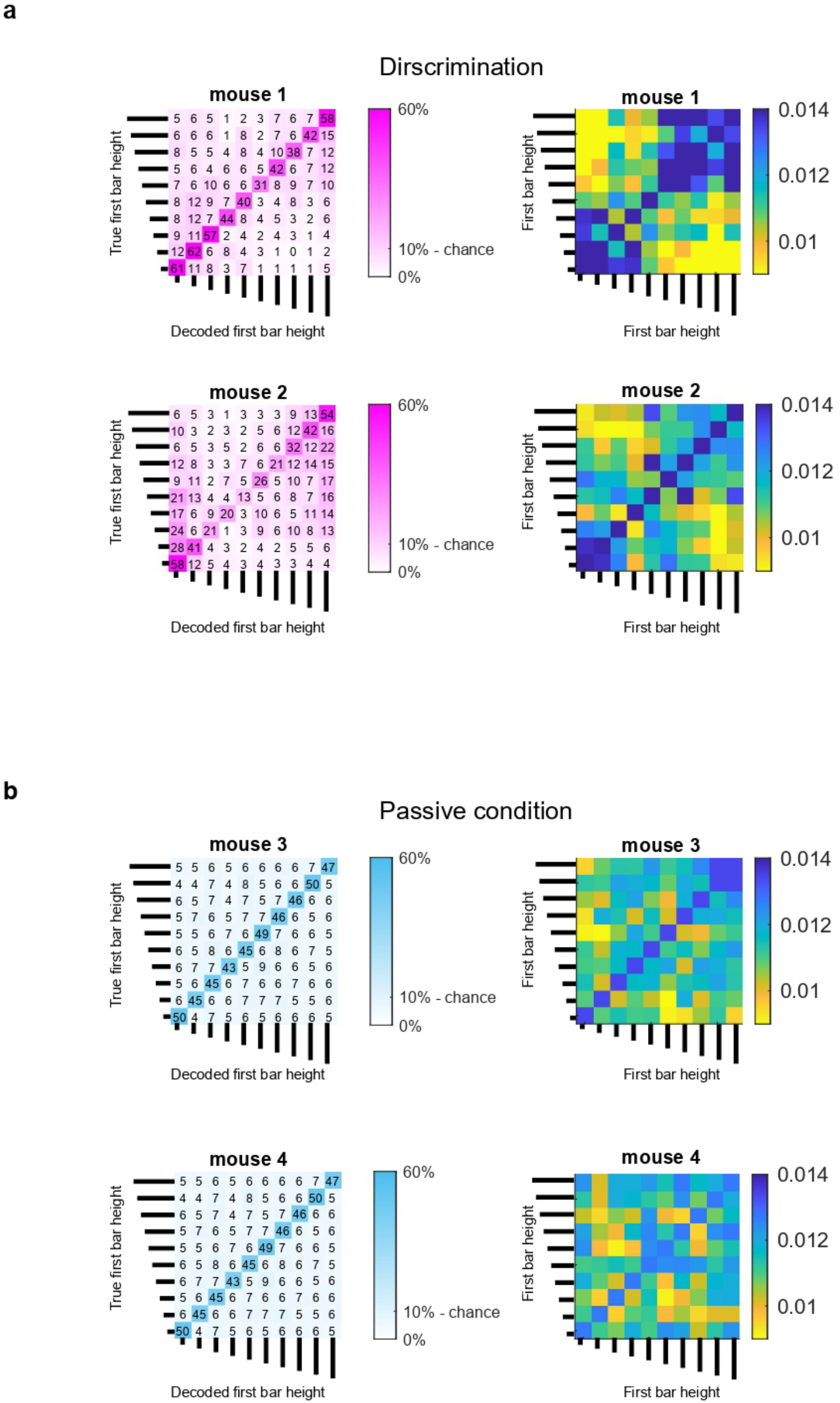
(associated with Fig. 2): Bayesian decoder confusion matrices and population-vector (PV) covariance heat maps for four individual mice. **a**, Discrimination task (active behavior). *Left:* Confusion matrices from a Bayesian decoder, pooled across all sessions for each mouse (Mouse 1: *n* = 10 sessions; Mouse 2: *n* = 13 sessions). Color and overlaid values indicate decoder accuracy, defined as the probability of a correctly decoded trial for each matrix element; chance level is 10%. *Right:* Heat maps of the mean PV covariance matrix computed from the same sessions and the same cell population used for decoding. **b**, Passive condition. Same as (a), shown for two additional mice recorded during passive sessions.

**Extended Data Fig. 2.**
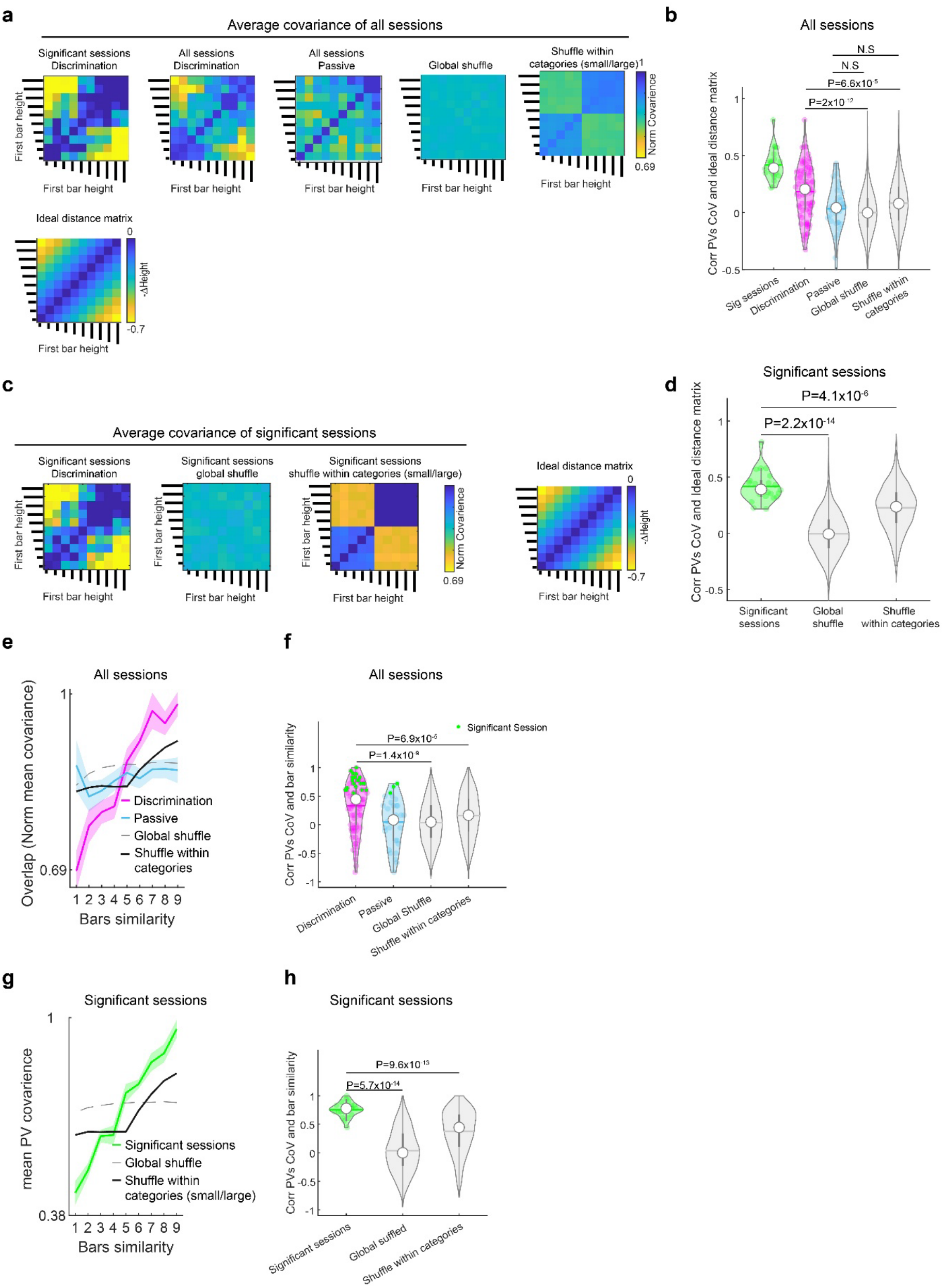
(associated with Fig. 2): Neural organization cannot be explained by small–large height categorization. **a**, Heat maps of mean PV covariance matrices. Left to right: (1) mean covariance matrix averaged across significant discrimination sessions (n = 6 mice, 26 sessions); (2) mean covariance matrix averaged across all discrimination sessions (n = 6 mice, 78 sessions); (3) mean covariance matrix averaged across passive sessions (n = 3 mice, 32 sessions); (4) mean covariance matrix from the global shuffle control, in which PVs were randomly permuted across height bins within each session and the covariance matrix was recomputed (1,000 shuffles/session; total sessions = 110); (5) mean covariance matrix from shuffle within categories control, in which PVs were permuted only within the “small” (5 smallest heights) and “large” (5 largest heights) categories within each session and the covariance matrix was recomputed (1,000 shuffles/session; total sessions = 110). **b**, Distribution of per-session Pearson correlations between each session’s observed PV covariance matrix and the ideal height-similarity matrix (derived from absolute height differences; see Methods). Left to right: (1) green, significant discrimination sessions (n = 6 mice, 26 sessions); (2) magenta, all discrimination sessions (n = 6 mice, 78 sessions); (3) blue, passive sessions (n = 3 mice, 32 sessions); (4) gray, global shuffle control, in which PVs were randomly permuted across height bins within each session and the correlation was recomputed (1,000 shuffles/session; total sessions = 110); (5) shuffle within categories control, in which PVs were permuted only within the “small” (5 smallest heights) and “large” (5 largest heights) categories within each session and the correlation was recomputed (1,000 shuffles/session; total sessions = 110). Discrimination vs global shuffled: two-sided Wilcoxon rank-sum, *W* = 2668, Z= 5.6 p =2× 10^−12^. Discrimination versus shuffle within categories (n=6 mice, n=78 sessions): two-sided Wilcoxon signed-rank test, *W* = 2668, Z= 5.6 p =6.6× 10^−5^ (see methods). **c**, same as **a**, restricted to significant sessions. Left to right: (1) significant discrimination sessions (n = 6 mice, 26 sessions); (2) global height-bin shuffle(1,000 shuffles/session; total sessions = 26); (3) shuffle within categories control (1,000 shuffles/session; total sessions = 26). **d**, same as **b**, restricted to significant sessions. Left to right: (1) green, significant discrimination sessions (n = 6 mice, 26 sessions); (2) gray, global height-bin shuffle (1,000 shuffles/session; total sessions = 26); (3) shuffle within categories (1,000 shuffles/session; total sessions = 26). **S**ignificant discrimination sessions versus global shuffled: two-sided Wilcoxon rank-sum, *W* = 2668, Z= 5.6 p =2. 2 × 10^−14^. **S**ignificant discrimination sessions versus shuffle within categories (n=6 mice, n=78 sessions): two-sided Wilcoxon signed-rank test, *W* = 2668, Z= 5.6 p =4.1× 10^−6^ (see Methods). **e**, Session-average overlap similarity curves showing mean PV covariance as a function of bar-height similarity (lines, mean; shaded regions±*s. e. m*). Magenta, discrimination task (n=6 mice, n=78 sessions); blue passive condition (n=3 mice, n=32 sessions); grey dashed line, Global shuffle control (1,000 shuffles/session; total sessions = 110 sessions); black line, shuffle within categories control, in which PVs were permuted only within the “small” (5 smallest heights) and “large” (5 largest heights) categories within each session and the correlation was recomputed (1,000 shuffles/session; total sessions = 110 sessions). **f**, Distributions of per-session correlations between mean PV covariance (population overlap) and bar-height similarity. Left to right: (1) Magenta, discrimination sessions (n=6 mice, n=78 sessions); (2) blue, passive sessions (n=3 mice, n=32 sessions);(3) grey, Global shuffle; (4) grey, shuffle within categories control. Discrimination versus global shuffle (see methods) two-sided Wilcoxon signed-rank test, *W* =7776, Z=5.8 p = 1.4× 10^−9^. Discrimination versus shuffle within categories (see methods) two-sided Wilcoxon signed-rank test, *W* =7776, Z=5.8 p = 6.9× 10^−5^. Green dots indicate individual sessions with significant overlap-similarity correlations (Global shuffle test, p<0.05; discrimination, n=26 significant sessions (33.3%) (n=6 mice); passive n=3 significant sessions (n=2 animals)). **g**, same as **e**, restricted to significant discrimination sessions only (green; n=6 mice, 26 sessions). Global shuffle control (grey dashed line; 1,000 shuffles/session; total sessions =26 sessions); shuffle within categories control (black line; 1,000 shuffles/session; total sessions = 26 sessions). **h**, same as f, restricted to significant discrimination sessions only. Left to right: (1) Significant discrimination sessions (Green; n=6 mice, n=26 sessions); (2) global shuffle(grey); (3) shuffle within categories control(grey). Significant discrimination sessions versus global shuffle (see methods) two-sided Wilcoxon signed-rank test, *W* =7776, Z=5.8 p = 5.7× 10^−14^. Significant discrimination sessions versus shuffle within categories (see methods) two-sided Wilcoxon signed-rank test, *W* =7776, Z=5.8 p = 6.9× 10^−13^

**Extended Data Fig. 3.**
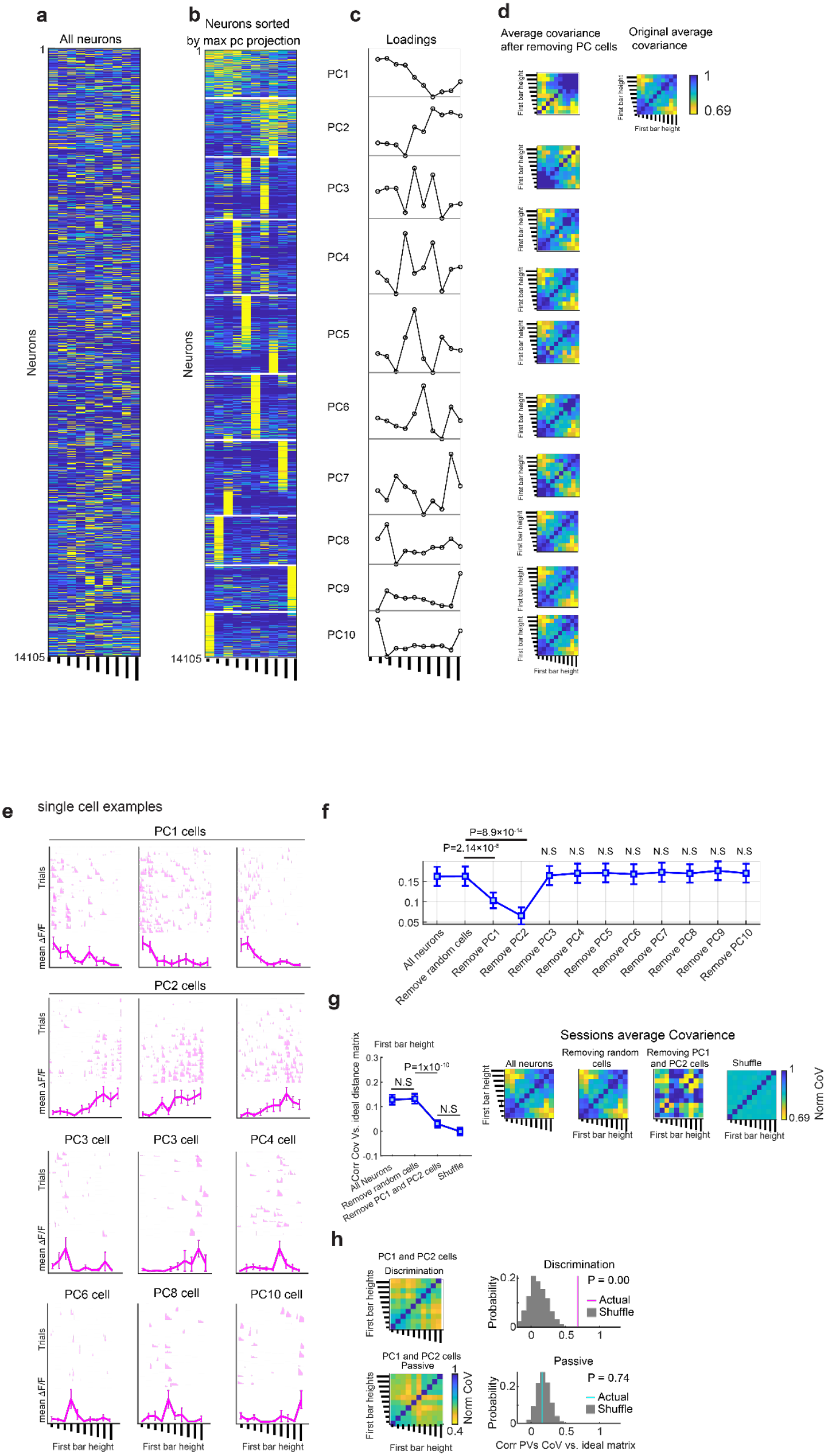
(associated with Fig. 3): Neurons with monotonic tuning across height space underlie population organization in the discrimination task (all neurons). **a**, Tuning curves for all neurons from the discrimination task (n=6 mice, n=78 sessions, n=14105 neurons). Each row represents a different neuron’s normalized ΔF/F (color) vs first bar height. **b**, Same neurons as **a**, but reordered such that each neuron is classified by the principal component (PC) on which it has its maximum projection (n= 3409 cells of PC1 and PC2, n=24% of total cells). **c**, The loadings of the 10 different PCs. **d**, Population vector (PV) covariance matrices (as in **Fig. 2h**) using all neurons (top right; same as **Fig. 2j**) or removing neurons from each of the PC groups one at a time. **e**, Single neuron example tuning curves. **f**, Y-axis, Mean correlations across all discrimination sessions (n=78 sessions) between real neural PV covariance matrices and ideal distance matrix (from **Fig. 2m**); mean ± s.e.m. X-axis, real neural PV covariance matrices consisted of all neurons, removal of each PC group of neurons one at a time, or removal of an equal number of random (not PC group classified) neurons. Remove random cell versus remove PC1: two-sided Wilcoxon sign-rank, *W* = 2435, Z=4.7, p = 2.4× 10^−6^, Remove random cell versus. remove PC2: two-sided Wilcoxon sign-rank, *W* = 2970, Z=7.4, p = 8.9× 10^−14^ **g**, Left, same as **e**, but PV covariance matrices consisting of all neurons, removal of both PC1 and PC2 groups, removal of an equal number of random (not PC1+PC2 classified) neurons, or random shuffled PVs vs height relationship. Right, corresponding covariance matrices for analysis groups at left. All neurons (n=78 sessions) Vs remove random cells (n=78 sessions): two-sided Wilcoxon signed-rank test, *W* =1162, Z= −1.7 p =0.08 (Not significant). Remove PC1 and PC2 cells versus remove random cells: two-sided Wilcoxon signed-rank test, *W* =2774, Z=6.4 p =1× 10^−10^, Remove PC1 and PC2 cells Vs. shuffle: two-sided Wilcoxon signed-rank test, *W* = 1808, Z=1.5 p =0.11. **h**, Left, PV covariance matrices computed using only PC1 and PC2 neurons groups for all discrimination task sessions (top) and all passive condition sessions (bottom). Right, Mean correlations across between real neural PV covariance matrices and model optimal behavior representation-distance matrix (color) compared to a null shuffle distribution for discrimination sessions (top) and passive sessions (bottom). Null distribution from shuffling the height order within each neuron’s tuning curve, re-projecting the shuffled tuning curves onto the PC’s, and reselecting PC1 and PC2 neurons.

**Extended Data Fig. 4.**
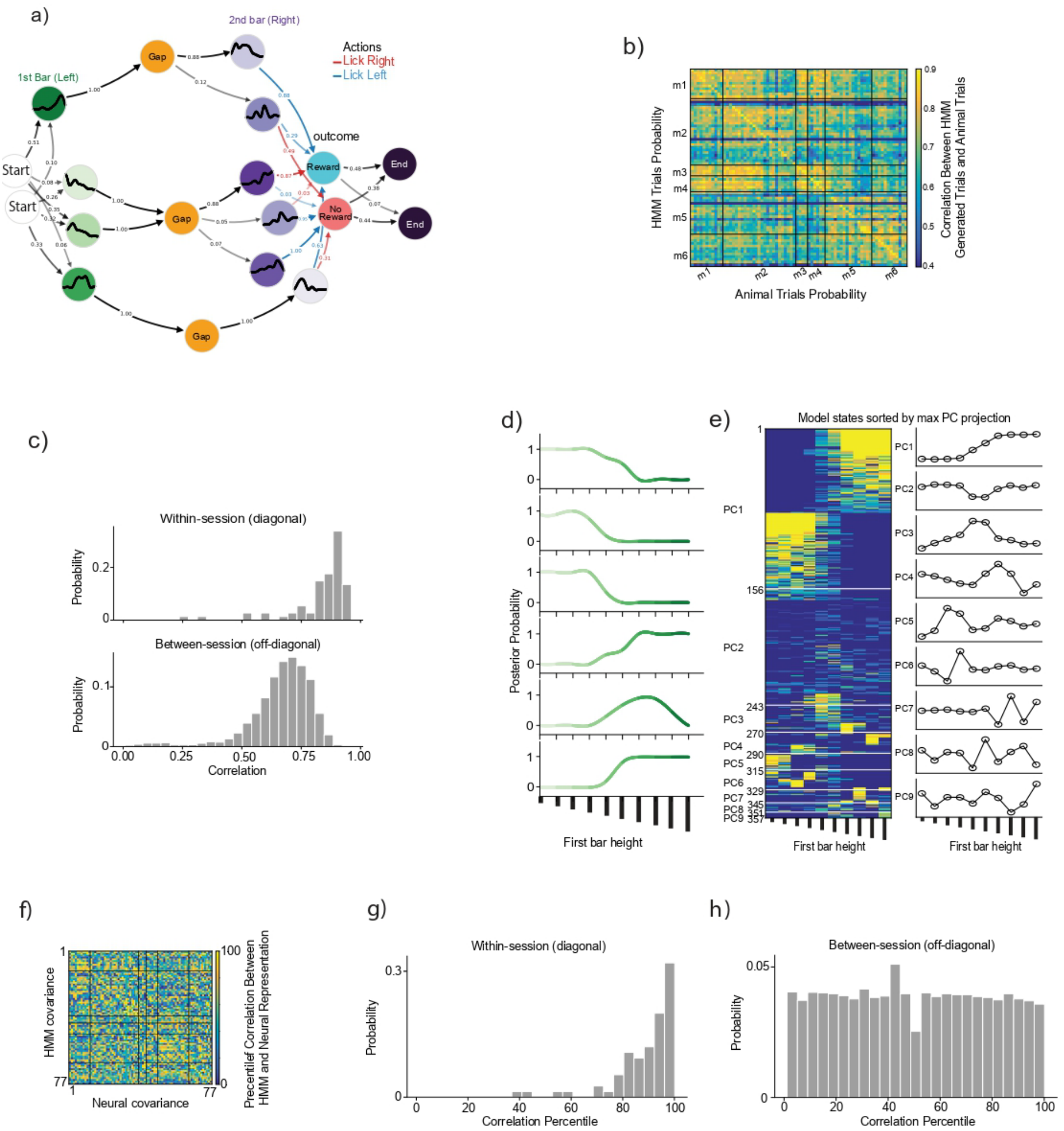
(associated with Fig. 4) **a**, Example HMM graph fit to a single session (n=# number of trials in session). Nodes represent hidden states, colored by the color of the observation with the highest emission probability (matching the observation color in a). The node’s internal line plot shows how the emission probability changes as a function of bar height. Arrows indicate transition probabilities between states, with numbers indicating the transition probabilities. Red arrows indicate transitions following a lick-right choices; blue arrows indicate transitions following lick-left choices. **b**, Matrix of correlations (correlation ranks) between HMM-generated choice-observation probabilities and actual behavior choice-observation probabilities for each sessions. Each row (y-axis) is a model from one session; each column (x-axis) is actual behavior from one session. Colors show the correlation between the corresponding HMM-generated probabilities and actual behavior probabilities. Diagonal entries are the within-session correlations (model and behavior from same session). Off-diagonal are entries between-sessions correlations (model from one session vs. behavior from another). **c**, top: histogram of correlations for within-session comparisons (the diagonal in (a)). Bottom: histogram of correlations for between-session comparisons (the off-diagonal in (a)). **d**, Examples of hidden state posterior probabilities *P*(*s*_*h*_|*o*_*h*_) as a function of first bar height *h*. Note that some of the states increase or decrease their posterior probability monotonically with bar height, while others are high for a particular height. **e**, Left: posterior probability of all states with height emission probability for first bar height are shown and ordered by the principle component (PC) on which each state’s population vector has its largest projection, grouping states by their dominant height related pattern. Right: 10 PC loading. **f**, Matrix of correlations (correlation ranks) between session HMM-generated PV covariance and sessions Neural PV covariance. Each row (y-axis) is a HMM-generated PV covariance from one session; each column (x-axis) is sessions Neural PV covariance from one session. Colors show the correlation between the corresponding HMM-generated PV covariance and Neural PV covariance. Diagonal entries are the within-session correlations (model and behavior from same session). Off-diagonal are entries between-sessions correlations (model from one session vs. behavior from another). **g**, histogram of correlations for within-session comparisons (the diagonal in (e)). **h**, histogram of correlations for between-session comparisons (the off-diagonal in (e)).

## Notes

### Competing Interest Statement

The authors have declared no competing interest.

## References

1 Nadel, L. & Moscovitch, M. Memory consolidation, retrograde amnesia and the hippocampal complex. Curr Opin Neurobiol 7, 217–227 (1997). 10.1016/s0959-4388(97)80010-4

2 Tulving, E., Donaldson, W., Bower, G. H. & United States. Office of Naval Research. Organization of memory. (Academic Press, 1972).

3 Scoville, W. B. & Milner, B. Loss of recent memory after bilateral hippocampal lesions. J Neurol Neurosurg Psychiatry 20, 11–21 (1957). 10.1136/jnnp.20.1.11

4 Behrens, T. E. J. et al. What Is a Cognitive Map? Organizing Knowledge for Flexible Behavior. Neuron 100, 490–509 (2018). 10.1016/j.neuron.2018.10.002

5 O’Keefe, J. & Dostrovsky, J. The hippocampus as a spatial map. Preliminary evidence from unit activity in the freely-moving rat. Brain Res 34, 171–175 (1971). 10.1016/0006-8993(71)90358-1

6 O’Keefe, J. & Nadel, L. The hippocampus as a cognitive map. (Clarendon Press; Oxford University Press, 1978).

7 Buzsáki, G. & Tingley, D. Space and Time: The Hippocampus as a Sequence Generator. Trends Cogn Sci 22, 853–869 (2018). 10.1016/j.tics.2018.07.006

8 Dabaghian, Y., Brandt, V. L. & Frank, L. M. Reconceiving the hippocampal map as a topological template. Elife 3, e03476 (2014). 10.7554/eLife.03476

9 Rueckemann, J. W., Sosa, M., Giocomo, L. M. & Buffalo, E. A. The grid code for ordered experience. Nature Reviews Neuroscience 22, 637–649 (2021).

10 Penfield, W. & Milner, B. Memory deficit produced by bilateral lesions in the hippocampal zone. AMA Arch Neurol Psychiatry 79, 475–497 (1958). 10.1001/archneurpsyc.1958.02340050003001

11 Raju, R. V. et al. Space is a latent sequence: A theory of the hippocampus. Sci Adv 10, eadm8470 (2024). 10.1126/sciadv.adm8470

12 Dragoi, G. & Tonegawa, S. Preplay of future place cell sequences by hippocampal cellular assemblies. Nature 469, 397–401 (2011). 10.1038/nature09633

13 Dombeck, D. A., Harvey, C. D., Tian, L., Looger, L. L. & Tank, D. W. Functional imaging of hippocampal place cells at cellular resolution during virtual navigation. Nat Neurosci 13, 1433–1440 (2010). 10.1038/nn.2648

14 Aronov, D., Nevers, R. & Tank, D. W. Mapping of a non-spatial dimension by the hippocampal-entorhinal circuit. Nature 543, 719–722 (2017). 10.1038/nature21692

15 Shahbaba, B. et al. Hippocampal ensembles represent sequential relationships among an extended sequence of nonspatial events. Nat Commun 13, 787 (2022). 10.1038/s41467-022-28057-6

16 MacDonald, C. J., Carrow, S., Place, R. & Eichenbaum, H. Distinct hippocampal time cell sequences represent odor memories in immobilized rats. J Neurosci 33, 14607–14616 (2013). 10.1523/JNEUROSCI.1537-13.2013

17 Terada, S., Sakurai, Y., Nakahara, H. & Fujisawa, S. Temporal and Rate Coding for Discrete Event Sequences in the Hippocampus. Neuron 94, 1248–1262 e1244 (2017). 10.1016/j.neuron.2017.05.024

18 Nieh, E. H. et al. Geometry of abstract learned knowledge in the hippocampus. Nature 595, 80–84 (2021). 10.1038/s41586-021-03652-7

19 Knudsen, E. B. & Wallis, J. D. Hippocampal neurons construct a map of an abstract value space. Cell 184, 4640–4650 e4610 (2021). 10.1016/j.cell.2021.07.010

20 Purandare, C. S. et al. Moving bar of light evokes vectorial spatial selectivity in the immobile rat hippocampus. Nature 602, 461–467 (2022). 10.1038/s41586-022-04404-x

21 Pastalkova, E., Itskov, V., Amarasingham, A. & Buzsaki, G. Internally generated cell assembly sequences in the rat hippocampus. Science 321, 1322–1327 (2008). 10.1126/science.1159775

22 MacDonald, C. J., Lepage, K. Q., Eden, U. T. & Eichenbaum, H. Hippocampal “time cells” bridge the gap in memory for discontiguous events. Neuron 71, 737–749 (2011). 10.1016/j.neuron.2011.07.012

23 Kraus, B. J., Robinson, R. J., 2nd, White, J. A., Eichenbaum, H. & Hasselmo, M. E. Hippocampal “time cells”: time versus path integration. Neuron 78, 1090–1101 (2013). 10.1016/j.neuron.2013.04.015

24 Modi, M. N., Dhawale, A. K. & Bhalla, U. S. CA1 cell activity sequences emerge after reorganization of network correlation structure during associative learning. Elife 3, e01982 (2014). 10.7554/eLife.01982

25 Kraus, B. J. et al. During Running in Place, Grid Cells Integrate Elapsed Time and Distance Run. Neuron 88, 578–589 (2015). 10.1016/j.neuron.2015.09.031

26 Mau, W. et al. The Same Hippocampal CA1 Population Simultaneously Codes Temporal Information over Multiple Timescales. Curr Biol 28, 1499–1508 e1494 (2018). 10.1016/j.cub.2018.03.051

27 Heys, J. G. & Dombeck, D. A. Evidence for a subcircuit in medial entorhinal cortex representing elapsed time during immobility. Nature Neuroscience 21, 1574–1582 (2018). 10.1038/s41593-018-0252-8

28 Heys, J. G., Wu, Z., Allegra Mascaro, A. L. & Dombeck, D. A. Inactivation of the Medial Entorhinal Cortex Selectively Disrupts Learning of Interval Timing. Cell Rep 32, 108163 (2020). 10.1016/j.celrep.2020.108163

29 Shimbo, A., Izawa, E. I. & Fujisawa, S. Scalable representation of time in the hippocampus. Sci Adv 7 (2021). 10.1126/sciadv.abd7013

30 Taxidis, J. et al. Differential Emergence and Stability of Sensory and Temporal Representations in Context-Specific Hippocampal Sequences. Neuron 108, 984–998 e989 (2020). 10.1016/j.neuron.2020.08.028

31 Omer, D. B., Las, L. & Ulanovsky, N. Contextual and pure time coding for self and other in the hippocampus. Nat Neurosci 26, 285–294 (2023). 10.1038/s41593-022-01226-y

32 Tacikowski, P., Kalender, G., Ciliberti, D. & Fried, I. Human hippocampal and entorhinal neurons encode the temporal structure of experience. Nature 635, 160–167 (2024). 10.1038/s41586-024-07973-1

33 Whittington, J. C. R. et al. The Tolman-Eichenbaum Machine: Unifying Space and Relational Memory through Generalization in the Hippocampal Formation. Cell 183, 1249–1263.e1223 (2020). 10.1016/j.cell.2020.10.024

34 Cohen, N. J. & Eichenbaum, H. Memory, amnesia, and the hippocampal system. (MIT press, 1993).

35 Eichenbaum, H. & Cohen, N. J. Can we reconcile the declarative memory and spatial navigation views on hippocampal function? Neuron 83, 764–770 (2014).

36 Eichenbaum, H., Dudchenko, P., Wood, E., Shapiro, M. & Tanila, H. The hippocampus, memory, and place cells: is it spatial memory or a memory space? Neuron 23, 209–226 (1999).

37 George, D. et al. Clone-structured graph representations enable flexible learning and vicarious evaluation of cognitive maps. Nature Communications 12, 2392 (2021). 10.1038/s41467-021-22559-5

38 Dusek, J. A. & Eichenbaum, H. The hippocampus and memory for orderly stimulus relations. Proc Natl Acad Sci U S A 94, 7109–7114 (1997). 10.1073/pnas.94.13.7109

39 Bunsey, M. & Eichenbaum, H. Conservation of hippocampal memory function in rats and humans. Nature 379, 255–257 (1996). 10.1038/379255a0

40 Theves, S., Fernandez, G. & Doeller, C. F. The Hippocampus Encodes Distances in Multidimensional Feature Space. Curr Biol 29, 1226–1231 e1223 (2019). 10.1016/j.cub.2019.02.035

41 Davachi, L. & Wagner, A. D. Hippocampal contributions to episodic encoding: insights from relational and item-based learning. J Neurophysiol 88, 982–990 (2002). 10.1152/jn.2002.88.2.982

42 Zalesak, M. & Heckers, S. The role of the hippocampus in transitive inference. Psychiatry Res 172, 24–30 (2009). 10.1016/j.pscychresns.2008.09.008

43 Akrami, A., Kopec, C. D., Diamond, M. E. & Brody, C. D. Posterior parietal cortex represents sensory history and mediates its effects on behaviour. Nature 554, 368–372 (2018). 10.1038/nature25510

44 Fassihi, A., Akrami, A., Esmaeili, V. & Diamond, M. E. Tactile perception and working memory in rats and humans. Proc Natl Acad Sci U S A 111, 2331–2336 (2014). 10.1073/pnas.1315171111

45 Romo, R. & Salinas, E. Flutter discrimination: neural codes, perception, memory and decision making. Nat Rev Neurosci 4, 203–218 (2003). 10.1038/nrn1058

46 Romo, R., Brody, C. D., Hernández, A. & Lemus, L. Neuronal correlates of parametric working memory in the prefrontal cortex. Nature 399, 470–473 (1999). 10.1038/20939

47 Ashourian, P. & Loewenstein, Y. Bayesian inference underlies the contraction bias in delayed comparison tasks. PloS one 6, e19551 (2011).

48 Hollingworth, H. L. The central tendency of judgment. The Journal of Philosophy, Psychology and Scientific Methods 7, 461–469 (1910).

49 Romo, R., Hernández, A., Zainos, A., Lemus, L. & Brody, C. D. Neuronal correlates of decision-making in secondary somatosensory cortex. Nature Neuroscience 5, 1217–1225 (2002). 10.1038/nn950

50 Machens, C. K., Romo, R. & Brody, C. D. Flexible control of mutual inhibition: a neural model of two-interval discrimination. Science 307, 1121–1124 (2005).

51 Miller, P. & Wang, X.-J. Inhibitory control by an integral feedback signal in prefrontal cortex: a model of discrimination between sequential stimuli. Proceedings of the National Academy of Sciences 103, 201–206 (2006).

52 Miller, P., Brody, C. D., Romo, R. & Wang, X.-J. A recurrent network model of somatosensory parametric working memory in the prefrontal cortex. Cerebral Cortex 13, 1208–1218 (2003).

53 Barak, O., Sussillo, D., Romo, R., Tsodyks, M. & Abbott, L. F. From fixed points to chaos: three models of delayed discrimination. Prog Neurobiol 103, 214–222 (2013). 10.1016/j.pneurobio.2013.02.002

54 Stachenfeld, K. L., Botvinick, M. M. & Gershman, S. J. The hippocampus as a predictive map. Nature Neuroscience 20, 1643–1653 (2017). 10.1038/nn.4650

55 Recanatesi, S. et al. Predictive learning as a network mechanism for extracting low-dimensional latent space representations. Nature Communications 12, 1417 (2021). 10.1038/s41467-021-21696-1

56 Fang, C., Aronov, D., Abbott, L. F. & Mackevicius, E. L. Neural learning rules for generating flexible predictions and computing the successor representation. eLife 12, e80680 (2023). 10.7554/eLife.80680

57 Geerts, J. P., Chersi, F., Stachenfeld, K. L. & Burgess, N. A general model of hippocampal and dorsal striatal learning and decision making. Proceedings of the National Academy of Sciences 117, 31427–31437 (2020). 10.1073/pnas.2007981117

58 Sun, W. et al. Learning produces an orthogonalized state machine in the hippocampus. Nature 640, 165–175 (2025). 10.1038/s41586-024-08548-w

59 Theves, S., Neville, D. A., Fernández, G. & Doeller, C. F. Learning and Representation of Hierarchical Concepts in Hippocampus and Prefrontal Cortex. The Journal of Neuroscience 41, 7675–7686 (2021). 10.1523/jneurosci.0657-21.2021

60 McKenzie, S. et al. Hippocampal Representation of Related and Opposing Memories Develop within Distinct, Hierarchically Organized Neural Schemas. Neuron 83, 202–215 (2014). 10.1016/j.neuron.2014.05.019

61 Barron, H. C. et al. Neuronal Computation Underlying Inferential Reasoning in Humans and Mice. Cell 183, 228–243.e221 (2020). 10.1016/j.cell.2020.08.035

62 Pavlides, C. & Winson, J. Influences of hippocampal place cell firing in the awake state on the activity of these cells during subsequent sleep episodes. The Journal of Neuroscience 9, 2907–2918 (1989). 10.1523/jneurosci.09-08-02907.1989

63 Wilson, M. A. & McNaughton, B. L. Reactivation of hippocampal ensemble memories during sleep. Science 265, 676–679 (1994). 10.1126/science.8036517

64 Lee, A. K. & Wilson, M. A. Memory of sequential experience in the hippocampus during slow wave sleep. Neuron 36, 1183–1194 (2002). 10.1016/s0896-6273(02)01096-6

65 Pettit, N. L., Yuan, X. C. & Harvey, C. D. Hippocampal place codes are gated by behavioral engagement. Nature Neuroscience 25, 561–566 (2022). 10.1038/s41593-022-01050-4

66 Xuan, F., Li, G., Li, Y. & Dombeck, D. A. Modulation of speed-dependent acetylcholine release in the hippocampus by spatial task engagement. Cell Reports 44, 116443 (2025). 10.1016/j.celrep.2025.116443

67 Kleiner, M., Brainard, D. & Pelli, D. What’s new in Psychtoolbox-3? (2007).

68 Wichmann, F. A. & Hill, N. J. The psychometric function: I. Fitting, sampling, and goodness of fit. Perception & psychophysics 63, 1293–1313 (2001).

69 Wichmann, F. A. & Hill, N. J. The psychometric function: II. Bootstrap-based confidence intervals and sampling. Perception & psychophysics 63, 1314–1329 (2001).

70 Sheffield, M. E., Adoff, M. D. & Dombeck, D. A. Increased prevalence of calcium transients across the dendritic arbor during place field formation. Neuron 96, 490–504. e495 (2017).

71 Radvansky, B. A., Oh, J. Y., Climer, J. R. & Dombeck, D. A. Behavior determines the hippocampal spatial mapping of a multisensory environment. Cell reports 36 (2021).

72 Pachitariu, M. et al. Suite2p: beyond 10,000 neurons with standard two-photon microscopy. BioRxiv, 061507 (2016).

73 Dombeck, D. A., Khabbaz, A. N., Collman, F., Adelman, T. L. & Tank, D. W. Imaging large-scale neural activity with cellular resolution in awake, mobile mice. Neuron 56, 43–57 (2007).

74 Climer, J. R. & Dombeck, D. A. Information theoretic approaches to deciphering the neural code with functional fluorescence imaging. eneuro 8 (2021).

75 Bilmes, J. A. A gentle tutorial of the EM algorithm and its application to parameter estimation for Gaussian mixture and hidden Markov models. International computer science institute 4, 126 (1998).

